# Temporal variation in coastal fish assemblages and potential prey of marine mammals around Baltimore Harbour, Ireland, revealed by multi-marker environmental DNA metabarcoding

**DOI:** 10.64898/2026.12.29.777275

**Authors:** Lorenzo De Bonis, Lauren Kelly Rodriguez, Eileen Dillane, Thomas E. Reed, Belén Carro, Bettina Thalinger, Emer Rogan

**Affiliations:** School of Biological, Earth and Environmental Science, Distillery Fields, North Mall Campus, University College Cork, Cork, T23 TK30, Ireland; Sustainability Institute, Ellen Hutchins Building, 6 Lee Rd, Sunday’s Well, Cork, T23 XE10, Ireland; Applied Animal Ecology Research Unit, Department of Zoology, University of Innsbruck, Technikerstraße 25, 6020 Innsbruck, Austria; AllGenetics & Biology SL, Rúa Cubelos 21, Oleiros, A Coruña, 15172, Spain; WasserCluster Lunz - Biologische Station GmbH, Dr. Carl Kupelwieser Promenade 5, 3293 Lunz am See, Austria

**Keywords:** environmental DNA, metabarcoding, fish assemblages, potential prey, marine mammals, whale watching, Celtic Sea

## Abstract

Studying marine megafauna using environmental DNA (eDNA) offers insight into co-occurring communities and potential prey, yet the prey of whales and dolphins remains regionally understudied. Here, eDNA metabarcoding with two mitochondrial markers (12S and 16S) was used to characterize fish assemblages during opportunistic marine megafauna encounters on whale-watching trips off Baltimore Harbour (SW Ireland). Between April and November 2024, 103 water samples were collected on 40 sampling dates during encounters with minke whales, common dolphins, grey seals, and other megafauna. Fish assemblages varied by season (PERMANOVA R² = 0.09, p < 0.05), with blue whiting, pollack, anglerfish, and common dab characterizing spring and fivebeard rockling and European eel characterizing autumn. Sprat, an important forage fish, was detected in 94% of retained 16S samples, and its share of fish reads was generally highest from June to September. The 16S marker detected more taxa per sample (median 8 vs. 4, p < 0.05) and better resolved clupeid species, whereas 12S added key detections such as marine mammals, Atlantic mackerel, and *Trisopterus* species. After accounting for date and distance to shore, fish assemblages differed among megafauna encounter groups, driven mostly by samples collected near grey seals in nearshore habitat. These results indicate that routine opportunistic eDNA sampling can offer a low-cost platform for monitoring coastal fish assemblages associated with cetacean and seal encounters, providing seasonal prey baselines for marine megafauna hotspots.

## 1. Introduction

The analysis of environmental DNA (eDNA), the trace genetic material left by an animal in their environment, offers a promising alternative to conventional monitoring for assessing species presence and potential trophic interactions in a region. In particular, studying protected and rare marine megafauna via eDNA is beneficial as the sampling protocols are non-disruptive and do not require direct interaction. Furthermore, while conventional methods of studying marine megafauna–particularly cetaceans and seals–provide a limited scope of their spatiotemporal patterns, eDNA offers the unique opportunity to jointly study co-occurring and potential prey species. Thus, genetic material within a water sample can yield information regarding the larger marine community, rather than just the presence and relative abundance of the target animal itself (Miya, 2022).

To date, 27 cetacean species and two seal species, the grey seal (Halichoerus grypus) and harbour seal (Phoca vitulina), have been recorded in Irish waters (National Biodiversity Data Centre, 2026), of which seven are baleen whale species. Of these, fin (*Balaenoptera physalus*), minke (*B. acutorostrata*), and humpback whales (*Megaptera novaeangliae*) are the most frequently reported baleen species in the Celtic Sea (Giralt Paradell et al., 2024). While large-scale migrations of minke whales have been recorded in the NE Atlantic (e.g., Víkingsson and Heide-Jørgensen, 2015), minke whales are observed year-round in Irish coastal waters (Giralt Paradell et al., 2024), suggesting a more complex relationship with these habitats, likely reflecting prey availability. Reconstructing diet in marine mammals has typically involved examining scats (in the case of seals, for example Gosch et al., 2019) or stomach contents from stranded or bycaught cetaceans (e.g., Hernandez-Milian et al., 2016; Albrecht et al., 2026). In Scottish waters, minke whales are known to feed preferentially on northern krill (*Meganyctiphanes norvegica*), lesser sand eel (Ammodytes marinus), and herring (*Clupea harengus*) (Pierce et al., 2004). In Irish and adjacent waters, stable isotope analysis of baleen showed resource partitioning among fin, humpback, and minke whales, with minke whales feeding at the highest trophic level (Ryan et al., 2013), and isotope mixing models indicated that juvenile sprat and herring formed a large part of the diet of fin and humpback whales, with krill most important for fin whales (Ryan et al., 2014). However, these approaches, while useful over large study areas and long time scales, cannot resolve fine-scale habitat use or foraging areas. At finer scales, baleen whales in the Celtic Sea are associated with forage fish detected in herring acoustic surveys (Volkenandt et al., 2016).

Despite these monitoring efforts, trophic relationships and fine-resolution prey dynamics of marine mammals are still relatively unknown. The Celtic Sea is a large geographical area, which is important for commercial fisheries, targeting both demersal and pelagic fish species, including herring, whiting (Merlangius merlangus), and hake (*Merluccius merluccius*). There is considerable inter-annual variation in landings and recruitment of some of these fish species (e.g., Hernvann and Gascuel, 2020; Kempf et al., 2022). While fluctuations of commercial fish stocks are well documented, little is known about non-commercial fish species. Some information exists about the seasonal occurrence and abundance of certain elasmobranch species in the wider area (McInturf et al., 2026; Nykänen et al., 2018, 2020; Orrell et al., 2026a, 2026b) and larger teleost fish such as sunfish (*Mola mola*; Breen et al., 2017). A number of studies have described some of the fish communities in Lough Hyne–a semi-enclosed marine reserve (Hawkins et al., 2012; Minchin, 1987). More broadly, information on inshore fish community structure and distribution in Irish waters remains incomplete and not accessible to managers and policy-makers (Jovanovic et al., 2007).

Over the past 15 years, eDNA analyses associated with marine mammals have progressed extensively. Metabarcoding, which is a technique deployed on eDNA samples to assess the presence of multiple species within one sample, is carried out via PCR using primers which bind to DNA regions flanking a short fragment of DNA which is then sequenced on a Next Generation Sequencing platform to allow species/taxa to be identified. For fish, multiple metabarcoding markers have been developed since 2012 (Xiong et al., 2022) including the 12S “MiFish-U” and 16S “Fish16S” primers, both of which have been highly accredited for efficient and sensitive fish eDNA detection within water samples (Zhang et al., 2020) and high taxonomic resolution enabling the distinction of closely related species. For marine mammal prey studies in particular, choices in metabarcoding markers are critical as differences in taxonomic resolution and sequence recovery between markers can change the perceived composition of prey communities, for example by merging the sequence reads of two prey taxa that a marker is unable to delineate. Furthermore, eDNA can currently only indicate potential prey, such as the fish co-occurring near an animal, rather than confirmed dietary items unless supplemented by ancillary data from gut contents or fecal samples.

eDNA metabarcoding analyses can address the gaps that currently persist for Irish coastal marine mammals, especially cetaceans, and their co-occurring fish communities and potential prey species. Water samples for eDNA are relatively easy to collect, do not require an extensive research expedition with specialized crew and equipment, and are cost-effective. Opportunistic platforms, such as whale-watching vessels or ferries, can potentially provide routine instances in which eDNA samples can be collected as they are often already traversing through areas of research interest (Rodriguez et al., 2025b; Valsecchi et al., 2021). Sampling during megafauna encounters in particular can yield the presence of co-occurring eukaryotes, including fish species, whose genomic material has been deposited into the same area as that of the cetacean even without direct observation of those taxa. This is increasingly relevant as the distributions of small pelagic fish in the Northeast Atlantic, such as sardine, anchovy, and sprat, are shifting northward with warming waters (Heath et al., 2012; Montero-Serra et al., 2015), which may change the spatiotemporal distribution of cetaceans occurring throughout Irish coastal waters. Baselines of coastal fish assemblages and their seasonal patterns are needed to detect such changes and eDNA collected from opportunistic platforms offers a practical way to gather data.

Seawater environmental DNA samples collected around Roaringwater Bay/Baltimore Harbour in 2024 on whale-watching vessels were analyzed to characterize the coastal fish communities surrounding marine megafauna throughout the year. Roaringwater Bay and the islands is a Special Area of Conservation (SAC). It is a wide, shallow bay located on the south-west coast of Ireland. The SAC includes Baltimore harbour, and has a wide variety of reef and sediment habitats, subject to a range of wave exposures and tidal currents. Grey seal, harbour porpoise (Phocoena phocoena), and otters (*Lutra lutra*) are listed as species of importance in this area (National Parks and Wildlife Service, n.d.). In addition to that, whale watching vessels operate either seasonally or year round, focusing on baleen whales and smaller odontocetes. The composition of fish assemblages and the presence of potential prey groups over the sampling season were explored using two metabarcoding markers (12S and 16S rRNA). Further, species detections contributed by each marker were compared to investigate the effect of marker choice on species detection from eDNA samples. Finally, the variation of co-occurring fish communities among different species of marine mammals was explored, particularly between minke whales, common dolphins, and grey seals. This work represents a first seasonal baseline for the occurrence of coastal fish taxa and potential marine mammal prey off southwest Ireland and emphasizes the utilization of opportunistic eDNA sampling from whale-watching vessels for long-term monitoring efforts of coastal fish communities.

## 2. Materials and methods

### 2.1 Study area and sample collection

Sampling was conducted as a part of the Biodiversa+ eWHALE project (<u>ewhale.eu</u>) on board Whale Watch West Cork vessels in Baltimore Harbour (Ireland, Fig. 1) from April–November 2024. eDNA samples consisted of 50 liters of water collected from the surface near a marine megafauna species using a sterilized barrel and filtered through a 0.45 µm commercial eDNA filter (Waterra USA Inc.) using a peristaltic pump. Samples were also collected when multiple megafauna species were present during the same sampling event. Samples were occasionally collected with no megafauna observed at the surface (e.g., between encounters or after animals had dispersed; n = 15), but were not treated as megafauna-free control samples as they were collected on the same date and in the same proximity as samples that were recorded with megafauna present. For each sample, metadata including date, location, time, and observation of megafauna, including feeding behavior, were recorded. In case of multiple sampling events per trip, buckets were rinsed with seawater from locations far from target species. After filtration, air was pushed through the filters for one minute or until there was no residual water remaining in the housing. For preservation, 45 mL of TES storage buffer (0.1 M Tris, 10 mM EDTA, 2% sodium dodecyl sulfate; pH 8) was added to the filter housing and then shaken vigorously for at least one minute to ensure adequate coverage of the filter pores and subsequent lysis of cells within. During each trip, used eDNA filters were kept in an isolated, dark cooler, then immediately transported to University College Cork where they were stored at −20 °C until further processing.

**Figure 1.**
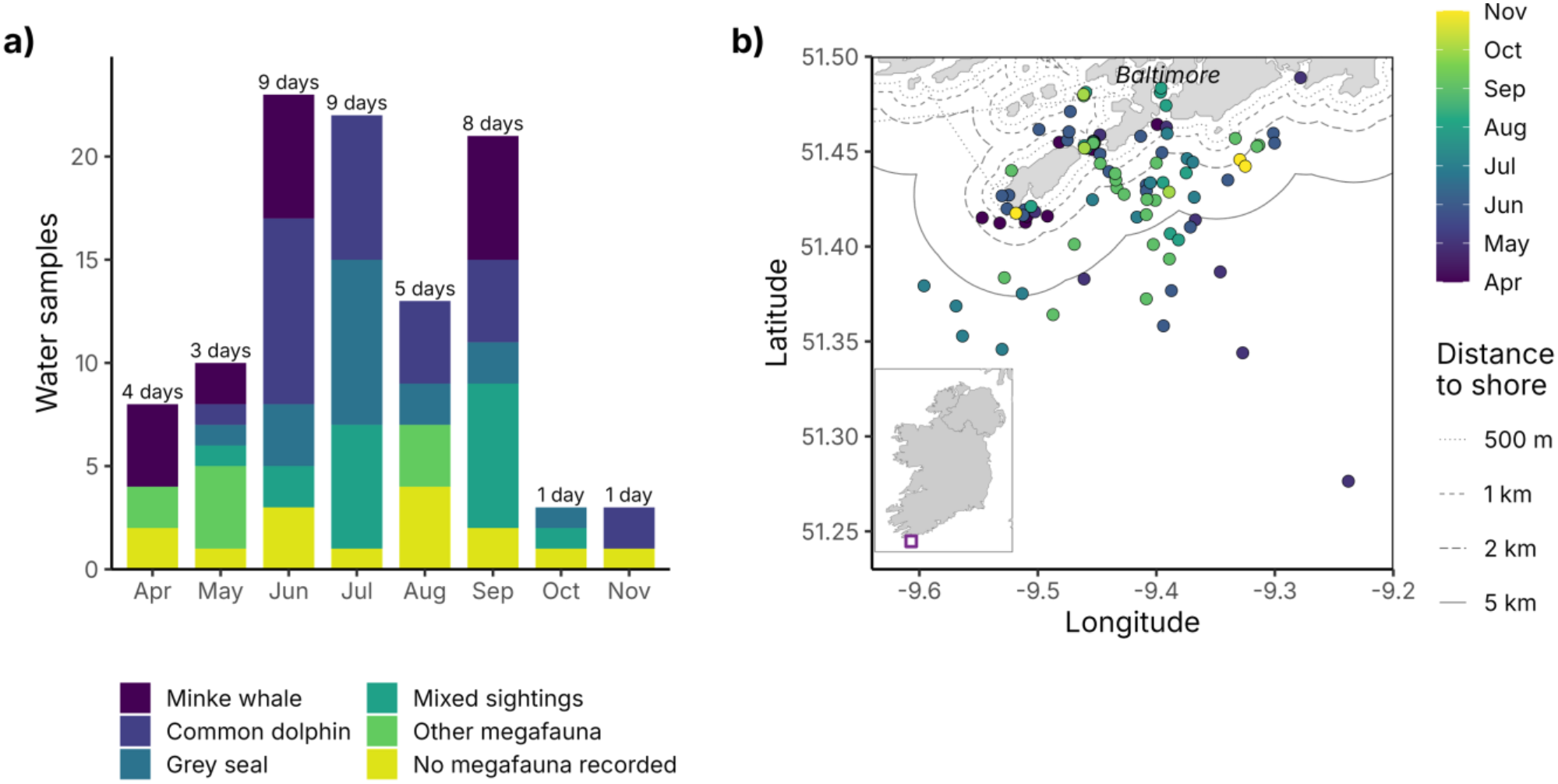
Sampling effort and locations off Baltimore Harbour from April through November 2024. a) Number of eDNA water samples collected each month colored according to the species which was encountered during sampling events. Numbers above the bars indicate the number of unique sampling dates within that month. b) Each point represents a sampling event in which an eDNA sample was collected, colors indicate the month at which the sample was collected. Lines show 0.5, 1, 2, and 5 km from the nearest coastline (calculated with GSHHG v2.3.7). The inset map shows the location of Baltimore Harbour in respect to the country of Ireland.

A pilot study in 2023 tested the 12S MiFish-U assay on six seawater samples collected off Baltimore between August and October 2023 (B2W, B3W, B5W–B8W), which were processed and sequenced by AllGenetics with the same protocol in a shared run. Pilot data were used only to evaluate the assay and were not included in any analysis (Supporting Information S6).

All sampling was conducted to minimize disturbance to marine megafauna species. Animals were approached slowly from behind and slightly to the side, avoiding any abrupt change in speed or direction. Water was collected in proximity to the animal while maintaining a safe distance in accordance with the conditions of license DER-CETACEAN-2023-67.

### 2.2 Sample processing and sequencing

Lysis and extraction were completed at University College Cork in a dedicated clean laboratory. Waterra filter capsules were processed using a precipitation-based protocol adapted from Pont et al. (2018). After thawing, filter capsules were agitated on an orbital platform shaker (∼300 rpm) for approximately 15 min to homogenize the lysate, and contents were transferred into 50 mL tubes. Tubes were centrifuged at 15,000 g for 15 min (6 °C). Following centrifugation, the supernatant was removed, and precipitation was performed by adding 33 mL of absolute ethanol and 1.5 mL of 3 M sodium acetate to each tube, which was then mixed gently and stored at −20 °C overnight. Following precipitation, tubes were incubated at room temperature for at least 30 min to facilitate pellet dissolution, before centrifugation at 15,000 g for 15 min (6 °C). Supernatants were decanted carefully and tubes were individually air-dried in a closed laminar flow hood for 5 min. The resulting DNA pellet was resuspended in 720 µL of TES buffer and 20 µL Proteinase K. Lysates were incubated at 56 °C for one hour and subsequently transferred to prelabeled 2 mL PCR-clean tubes for DNA extraction. Lysates were extracted using the DNeasy Blood & Tissue Kit (Qiagen, Hilden, Germany), following the optimized standard protocols for the eWHALE project (Rodriguez et al., 2024, 2025a).

DNA extracts were sent to AllGenetics & Biology SL (A Coruña, Spain; <u>allgenetics.eu</u>) for metabarcoding library preparation, sequencing, and preliminary bioinformatics. DNA concentration was first measured using the Qubit dsDNA High Sensitivity Assay (Thermo Fisher Scientific). Two mitochondrial metabarcoding markers were amplified across DNA extracts: the 12S MiFish-U primers (Miya et al., 2015) and the 16S Fish16S primers (Shaw et al., 2016). Primers were modified to include Illumina sequencing tags (Supporting Table 1).

PCR conditions for this project were optimized by AllGenetics to obtain amplification in as many samples as possible. First-round PCRs were run in triplicate in 12.5 µL containing 0.5 µM of each primer and Supreme NZYTaq 2x Green Master Mix (NZYTech). The 12S reactions contained 1.25 µL of template and 3.13 µL of master mix; the 16S reactions contained 2.5 µL of template, 6.25 µL of master mix, and 1X CES enhancer (Ralser et al., 2006). Cycling was 95 °C for 5 min; 35 cycles of 95 °C for 30 s, 55 °C for 45 s (12S) or 60 s (16S), and 72 °C for 45 s; and 72 °C for 7 min. Dual indices were attached in a second 5-cycle PCR (25 µL, 2.5 µL of first-round product, 1 µM indexed primers; annealing at 60 °C; Vierna et al., 2017). A no-template PCR control was included in every PCR round. The three first-round PCR replicates of each sample were pooled before the second PCR, resulting in a single library per sample and marker. Replicate no-template controls were pooled in the same way (12S: BPCRP1, BPCRP2; 16S: BPCRP3, BPCRP4). Library size was checked on 3% agarose gels, and libraries were purified with Mag-Bind RXNPure Plus beads (Omega Bio-tek), quantified with Qubit, pooled in equimolar amounts, and sequenced on a fraction of an Illumina NovaSeq 6000 PE250 flow cell, targeting 200,000 read pairs per sample and marker (target output 6 Gb per marker). Raw reads were deposited in the NCBI Sequence Read Archive under BioProject PRJNA1585403.

### 2.3 Sequence processing and taxonomic validation

Read quality was assessed with FastQC (Andrews, 2010) and summarized with MultiQC (Ewels et al., 2016). For both markers, 3′ adapter sequences were then trimmed with Cutadapt v4.9, and reads were processed in QIIME 2 (release 2025.4; Bolyen et al., 2019). Primers were removed with Cutadapt, and DADA2 (Callahan et al., 2016) was used for quality filtering, error-model learning, dereplication, inference of amplicon sequence variants (ASVs), merging of read pairs (minimum overlap 12 bp), and chimera removal. Reads from each marker were processed separately with settings adapted to amplicon length. 16S (∼68 bp after primer trimming) reads were not truncated to retain the shortest amplicons. 12S (∼172 bp after primer trimming) forward and reverse reads were truncated at 119 and 113 bp, respectively, as a preliminary size filter. This left enough overlap to merge MiFish target amplicons but not longer off-target products from bacterial DNA (the bacterial 16S rRNA gene; ∼255 bp), which the MiFish primers amplified extensively. Compared with untruncated processing, truncation retained slightly more target reads after co-amplification filtering (780,245 vs. 764,576) and more target ASVs (230 vs. 213; B. Carro, pers. comm.).

ASVs were assigned with BLASTn 2.15.0 (Camacho et al., 2009) against a local copy of the NCBI core_nt database (September 2025), using ≥97% identity, e-value ≤1e-05, ≥80% query coverage, and a maximum of five target sequences. 12S ASVs were first classified against MitoFish (Zhu et al., 2023) via Mitohelper (Lim and Thompson, 2021), using classify-consensus-vsearch in QIIME 2 with ≥98% identity and top hits only. Because most 12S ASVs remained unassigned with MitoFish, including all marine mammal ASVs, and some clupeid ASVs were assigned to non-regional species, all 12S ASVs were instead assigned with BLASTn against the core_nt database using the same parameters as for 16S. For both markers, BLASTn hits were summarized by lowest common ancestor (LCA) in which an ASV was assigned to species only when all hits agreed at species level, and otherwise to the lowest rank at which they agreed (Supporting Table 5). The rarefaction-based sample exclusion conducted by AllGenetics was retained as Supporting Information to visualize sequencing depth across all ASVs (rather than fish-exclusive; Supporting Figure 2).

**Figure 2.**
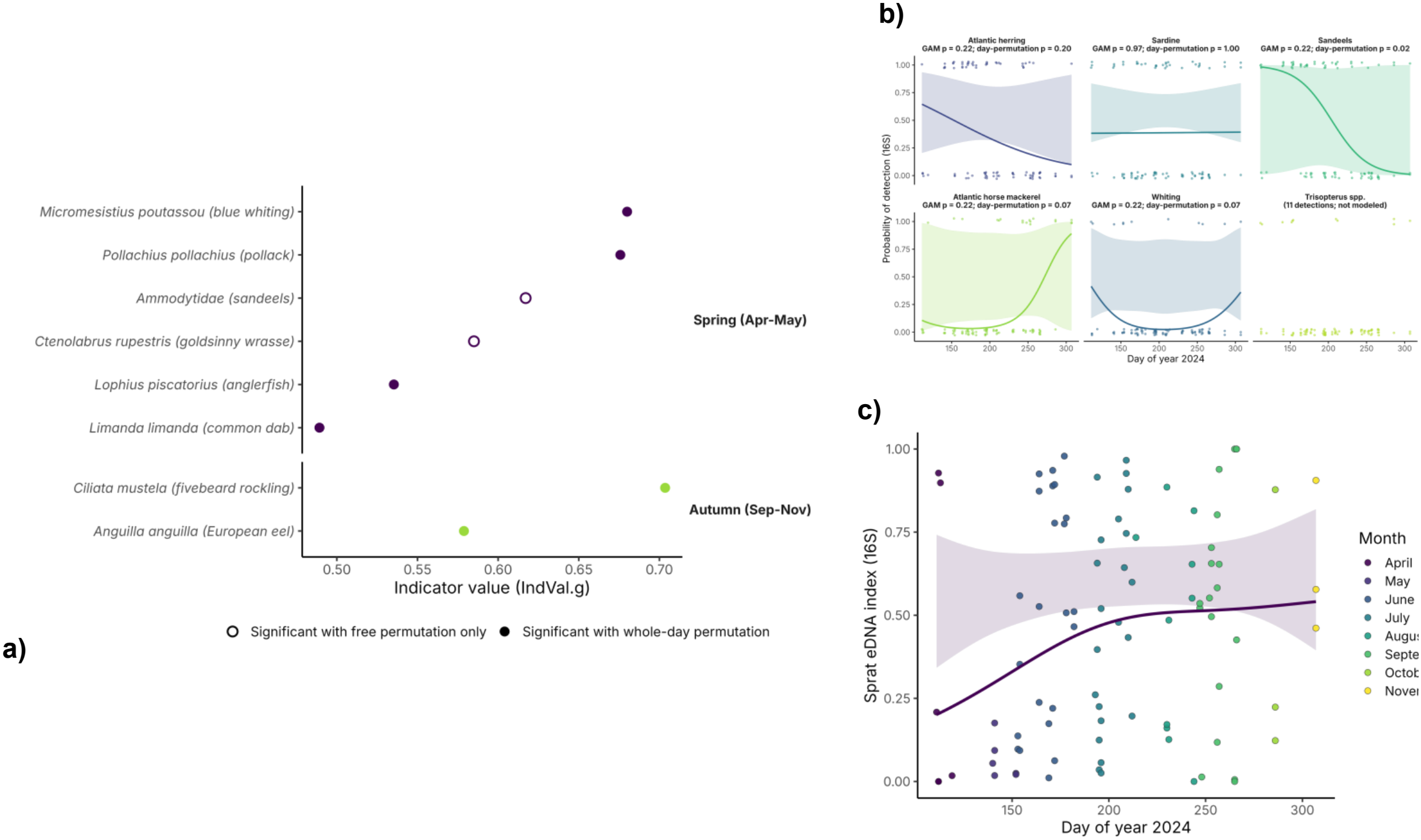
Seasonal indicator fish species detected with the 16S marker. a) Significant seasonal indicator taxa (BH p < 0.05) for spring (April–May, n = 12 samples) and autumn (September–November, n = 25 samples); filled circles remained significant when whole sampling days were permuted. b) Probability of detecting each main potential prey group over the sampling period, as explained by binomial GAMs (n = 92). Curves are predicted at the median distance to shore, with 95% confidence intervals. Points show detections (1) and non-detections (0) whereas titles of each graph show the BH-adjusted p-values for day of year. c) Sprat eDNA index shown by day of year, with a fitted beta GAM and 95% confidence interval.

### 2.4 Potential prey groups

As fish assemblages and potential prey were the focus of this study, analysis tables were built from ASV tables and BLASTn assignments provided by AllGenetics, so that the same rules could be applied to both markers while also retaining marine mammal ASVs. For each marker, the highest read count of each ASV in the two pooled PCR controls was subtracted from that ASV in every sample. Fish ASVs (*Actinopteri* and *Chondrichthyes*) were counted as detected in a sample only if they had ≥10 reads and ≥0.1% of that sample’s fish reads (García-Machado et al., 2023). ASVs were then summed by taxon and analyzed as presence/absence. A sample was retained for a marker if it yielded ≥500 fish reads after these steps. A fish-read threshold was used rather than rarefaction-curve saturation because analyses were based on presence/absence of fish taxa, whereas saturation was assessed across all ASVs, including non-target sequences, and depended on the chosen maximum rarefaction depth. Results were unchanged when the relative threshold was removed or set to 0.05% or 0.2% (Supporting Information S2).

All fish assignments were reviewed manually, and each taxon was reported at the lowest rank that the marker could reliably resolve (Supporting Table 4). Species not known from the NE Atlantic were moved to the lowest rank that remained plausible (e.g., the Pacific *Hippoglossoides elassodon* to *Hippoglossoides*). Taxa that a marker could not distinguish were grouped, e.g., sandeels (*Ammodytes*, *Hyperoplus*, *Gymnammodytes*) as *Ammodytidae* and sand smelts as *Atherina*. Likely food or laboratory contaminants (*Oncorhynchus mykiss*, *Oreochromis niloticus*, *Thunnus tonggol*, *Coregonus baunti*, *Lutjanus* sp.) were removed. Supporting Table 4 lists the original assignment, the accepted taxon and rank, the reason for any change, and, where applicable, the potential prey group of marine megafauna to which the taxon belongs, and the supporting source.

Seven potential prey groups were defined from documented diets of minke whales, common dolphins, and grey seals in the NE Atlantic: sprat (*Sprattus sprattus*), Atlantic herring (*Clupea harengus*), sardine (*Sardina pilchardus*), sandeels (*Ammodytidae*), Atlantic horse mackerel (*Trachurus trachurus*), whiting (*Merlangius merlangus*), and *Trisopterus* species. Atlantic mackerel (*Scomber scombrus*) is also a documented prey species, but was detected too rarely with 16S (n = five of 101 samples) to be modeled. Detections of these groups are interpreted as potential prey available near predators, not as evidence of consumption.

Sprat and herring are both key regional potential prey species, but are closely related, so it was necessary to establish which marker could reliably tell them apart prior to further analyses. All clupeid ASVs were therefore compared with complete mitochondrial reference genomes (*C. harengus*: KC193766, KC193728, KC193704; *S. sprattus*: NC_009593, MN122923). For each marker, the corresponding fragment was obtained from the reference genomes and the number of nucleotide differences was counted between them after primer trimming (Supporting Table 6). Sprat and herring differed at 8–10 positions in the 16S fragment, and every 16S clupeid ASV was identifiable as one species over the other. As 12S could not separate the two species (Section 3.1), 12S clupeid detections were reported as *Clupea/Sprattus*, and sprat and herring were analyzed separately using 16S only. The relative read share of sprat in 16S sequences was also used as an eDNA index (Section 2.5.2), which was the only analysis based on read proportions rather than presence/absence.

Marine mammal ASVs were taken from the 12S BLASTn assignments and summed by species. A species was considered detected with ≥10 reads and ≥0.1% of the sample’s vertebrate reads (i.e., fish and mammal), and detections in all 103 samples were compared descriptively with the species recorded at each encounter. Each sample was assigned to an encounter group from the field records: Minke present (minke whale recorded, with or without other species), Common dolphin only, Grey seal (grey seal recorded without minke whale), and None recorded (no megafauna noted). Samples with other species or combinations (Other) were too few to analyze and were excluded from group comparisons.

### 2.5 Statistical analyses

All analyses were run in R version 4.3.1 (2023-06-16) with the vegan, mgcv, and glmmTMB packages (Brooks et al., 2017; Oksanen et al., 2009; Pedersen et al., 2019); all code is available at https://github.com/laurenrodriguez/baltimore-fish-eDNA. 16S data were used for the seasonal and megafauna analyses, as 16S retained the most sequencing reads and high-resolution taxonomic assignments for ASVs. 12S data were used for the marker comparison and marine mammal detections. Community analyses used Jaccard dissimilarity on presence/absence of taxa detected in ≥10% of 16S samples. Day of year was utilized as linear and quadratic terms in models to allow non-monotonic seasonal change, and distance to shore (log10) was included as a habitat covariate. Distance to shore was calculated as the straight-line distance from each sampling coordinate to the nearest point of the full-resolution GSHHG v2.3.7 coastline, including islands (Wessel and Smith, 1996), extracted with GMT 6.5 (Wessel et al., 2019) and projected to UTM zone 29N. Distances were log10-transformed (minimum 10 m) for analysis.

#### 2.5.1 Seasonal fish community composition and instances of megafauna encounters

Fish community composition was analyzed using 16S presence/absence data for taxa occurring in at least 10% of samples (Jaccard dissimilarity). Analyses included the 92 samples collected during encounters with the four main megafauna groups, defined from field records as minke whale present (with or without other species; n = 33), common dolphin only (n = 25), grey seal (n = 19), and no megafauna recorded (n = 15); species recorded at fewer than five encounters were not analyzed as separate groups (Supporting Table 18). Change in community assemblages was tested with PERMANOVA (terms: day of year, day of year², distance to shore, and encounter group, each tested after accounting for the others; 999 permutations; Anderson and Walsh, 2013; Oksanen et al., 2009). To account for samples collected on the same date, the seasonal effect was also tested by permuting whole sampling days, and the encounter group effect by permuting labels among samples collected on the same day. Pairwise differences between encounter groups were tested with the same covariates and Benjamini–Hochberg (BH) adjustment (Benjamini and Hochberg, 1995). Homogeneity of dispersion among months and encounter groups was tested with betadisper (999 permutations), as PERMANOVA does not separate differences in sample composition from differences in spread. To assess whether the seasonal pattern depended on this subset, the seasonal model was also fitted to all 101 retained samples without encounter group (Supporting Information S8). Taxa characterizing spring (April–May), summer (June–August), and autumn (September–November), and each encounter group, were identified with indicator species analysis (IndVal.g; Dufrêne and Legendre, 1997; De Cáceres and Legendre, 2009), which combines how consistently a taxon occurs within a group with how restricted it is to that group. Each taxon was assigned to the group with its highest indicator value, and significance was assessed with 999 permutations and BH adjustment.

#### 2.5.2 Potential prey groups

The occurrence of potential prey groups (sprat, herring, sardine, sandeels, Atlantic horse mackerel, whiting, and *Trisopterus* spp.) was modeled in the same 92 samples with binomial GAMs, using day of year and distance to shore as smooth terms (k = 5 and 4, respectively), encounter group as a fixed effect, and sampling day as a random effect (fit by REML; Wood, 2011). *Trisopterus* detections were taken from either marker, using 16S only in samples without retained 12S data. The seasonal term was also tested by permuting whole sampling days (499 permutations). Groups with fewer than ten detections or non-detections were not modeled, and p-values were BH-adjusted across prey groups. The *Trisopterus* model separated completely, so its random-effect p-values were not estimable and were excluded from that adjustment. As sprat occurred in almost every sample (88 of 92), its relative signal was instead assessed as an eDNA index (Kelly et al., 2019), the only analysis based on read proportions rather than presence/absence. Sprat reads were calculated as a proportion of each sample’s fish reads and divided by the maximum proportion across samples. Index values were moved slightly away from 0 and 1 (Smithson and Verkuilen, 2006), and the index was modeled with a beta GAM (logit link) with the same terms as the prey groups.

#### 2.5.3 Paired marker comparison

The 12S and 16S markers were compared on samples retained for both markers after bioinformatic filtering. Taxa and families detected by each marker (or by only one) were counted, and the number of taxa per sample was compared using a paired Wilcoxon signed-rank test. For each taxon detected in more than five samples, an exact McNemar test (binomial; Pembury Smith and Ruxton, 2020) was used to identify whether one marker detected it more often. Sequencing depth within each sample was assessed with rarefaction curves of all ASVs and of fish ASVs against the number of reads (Supporting Figure 2). Fish taxon accumulation across samples was calculated for each marker and for both markers combined from presence/absence data, with sample order randomized 500 times to obtain the mean and standard deviation of richness. Total richness was estimated with Chao2 (Chao et al., 2009). To separate marker performance from sequencing depth, the 16S fish reads of each sample were randomly subsampled without replacement to that sample’s 12S fish read count, as 12S had fewer fish reads in all 88 sample pairs (median 4,444 reads, a median of 10% of 16S fish reads). Detection thresholds were then reapplied, and subsampling was repeated 200 times (Supporting Figure 7).

#### 2.5.4 Megafauna associations

To visualize associations between encounter groups and fish taxa, a bipartite network was constructed linking each encounter group to fish taxa, with links weighted by the proportion of samples in each group in which a taxon was detected; only links with detection in at least 30% of a group’s samples are shown, and taxa are highlighted as potential prey groups and/or grey seal indicators (Fig. 5). Within minke whale and common dolphin encounters for which feeding was recorded, the effect of observed feeding on fish community composition was tested with PERMANOVA as above, with predator identity as an additional covariate and labels permuted within sampling days. Finally, 12S marine mammal detections (Section 2.4) were compared descriptively with the species recorded at each encounter.

## 3. Results

### 3.1 Sampling coverage and validated detections

Between 20 April and 2 November 2024, 103 surface water samples (Waterra eDNA filters) were collected across 40 days. Samples received a median of 36,968 raw read pairs for 12S (interquartile range 27,862–44,381) and 72,525 for 16S (52,486–87,495; Supporting Figure 1). After bioinformatics and threshold filtering, 101 samples were retained for analysis for the 16S marker, 90 for the 12S marker, and 88 shared by both markers (Supporting Tables 3 and 8). With regard to fish reads, 16S yielded a median of 53,684 reads per sample (range = 1,821–146,929) and 12S a median of 4,444 (631–60,391). Only 18% of denoised 12S reads merged, compared with over 99% of 16S reads. The 12S MiFish-U primers also amplify a ∼255 bp fragment of bacterial 16S rRNA (Stoeckle et al., 2022), which was therefore too long to merge after reads were truncated to 119 and 113 bp, so only shorter amplicons (∼172 bp; likely vertebrates) were retained. The same bacterial co-amplification occurred in the 2023 pilot run (Supporting Information S6). PCR controls contained low read counts (<50) for target taxa, which were systematically subtracted from all samples in which reads of the same taxon occurred (Supporting Table 2). Across retained samples, 120 fish taxa were detected with both markers combined: 103 with 16S (32 occurring in ≥10% of samples and 44 in ≥5%) and 76 with 12S (20 in ≥10% and 30 in ≥5%). Every 16S ASV assigned to herring was 0–3 bp apart from herring reference sequences and 8–11 bp from sprat whereas every sprat ASV was 0–2 bp from sprat and 6–10 bp from herring. The dominant 12S clupeid ASV (222,616 reads, 81 samples) differed from both references at 2 positions, and only 4 ASVs (7,576 reads) matched herring at both diagnostic sites.

Although minke whales were observed during 33 sampling encounters, reads only occurred in four samples (n = 4–93 reads), with three samples passing the detection threshold (two of 33 with minke whales recorded, one sample without). The 2023 pilot study identified similar detection rates for marine mammals as well as the pattern of 12S reads being dominated by bacterial sequences rather than vertebrates (1.12 million vs. 0.55 million reads).

### 3.2 Temporal variation in fish and potential prey

Fish assemblages changed throughout the season (Supporting Figure 3). In the main model (n = 92 samples from 40 days), day of year (linear and quadratic terms) explained 9.3% of variation in the presence/absence of taxa detected with the 16S marker (PERMANOVA F = 4.93, p < 0.05), and the effect remained significant when whole sampling days were permuted (p < 0.05). Distance to shore explained little additional variation once encounter group was included (R² = 0.009, p = 0.54). Across all 101 retained samples without encounter group, day of year explained a similar share (R² = 0.089, p < 0.05) and distance to shore explained 3.5% (p < 0.05; Supporting Figure 4), and the seasonal effect held in most robustness checks, but was not significant when restricted to the few grid cells sampled in every season (n = 23–38; Supporting Table 10). Dispersion also differed among months (F = 5.21, p < 0.05), with samples from May, October, and November more taxon-rich (median 17.5 taxa) and more similar to each other than samples collected from June through September (median 7 taxa).

**Figure 3.**
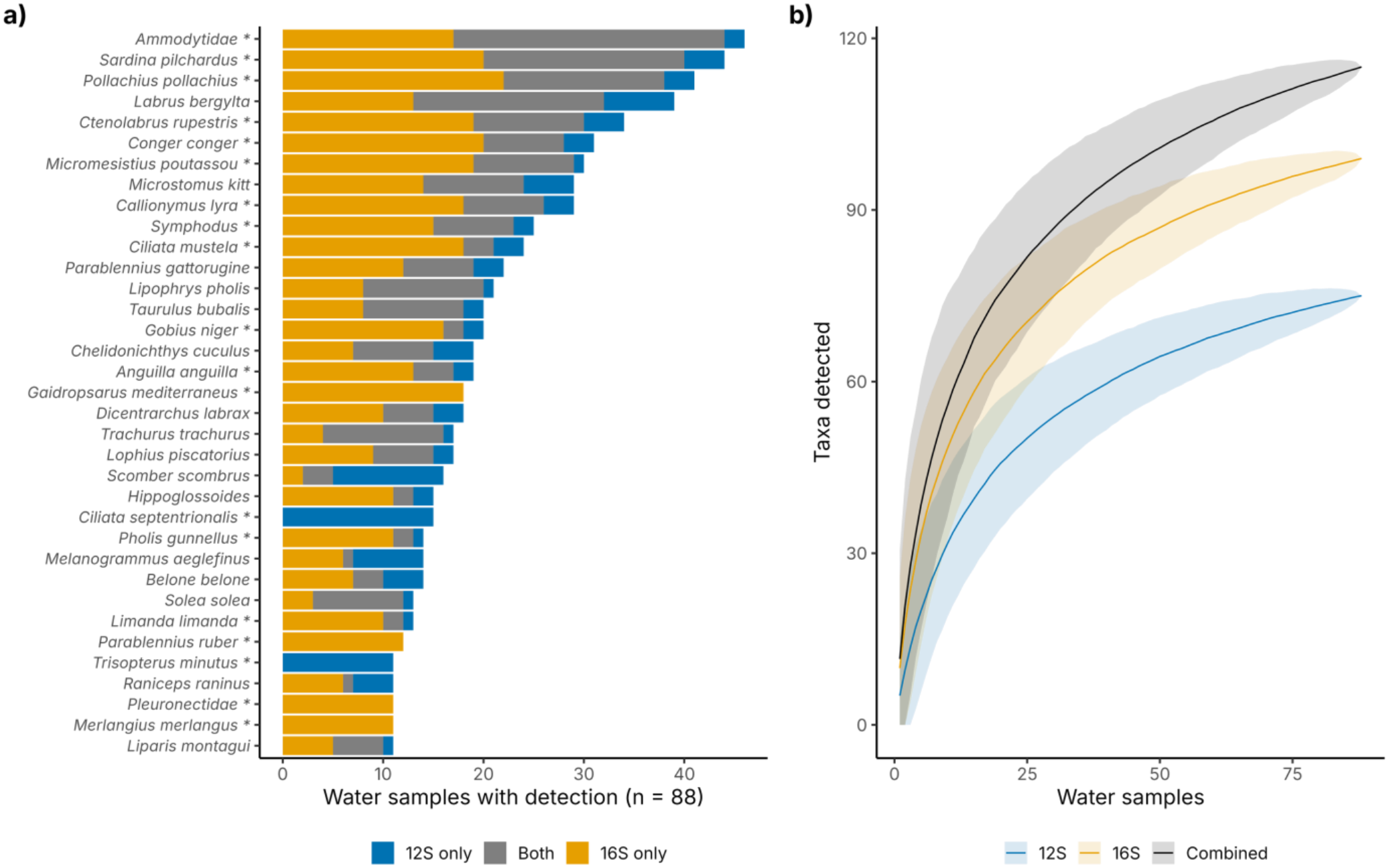
Comparison of 12S and 16S metabarcoding markers. a) Number of samples in which each taxon (detected in >5 samples) was detected either by 12S, 16S, or both. Asterisks mark taxa detected significantly more often by one marker (exact McNemar test, BH p < 0.05). b) Taxon accumulation curves for each marker and both combined.

**Figure 4.**
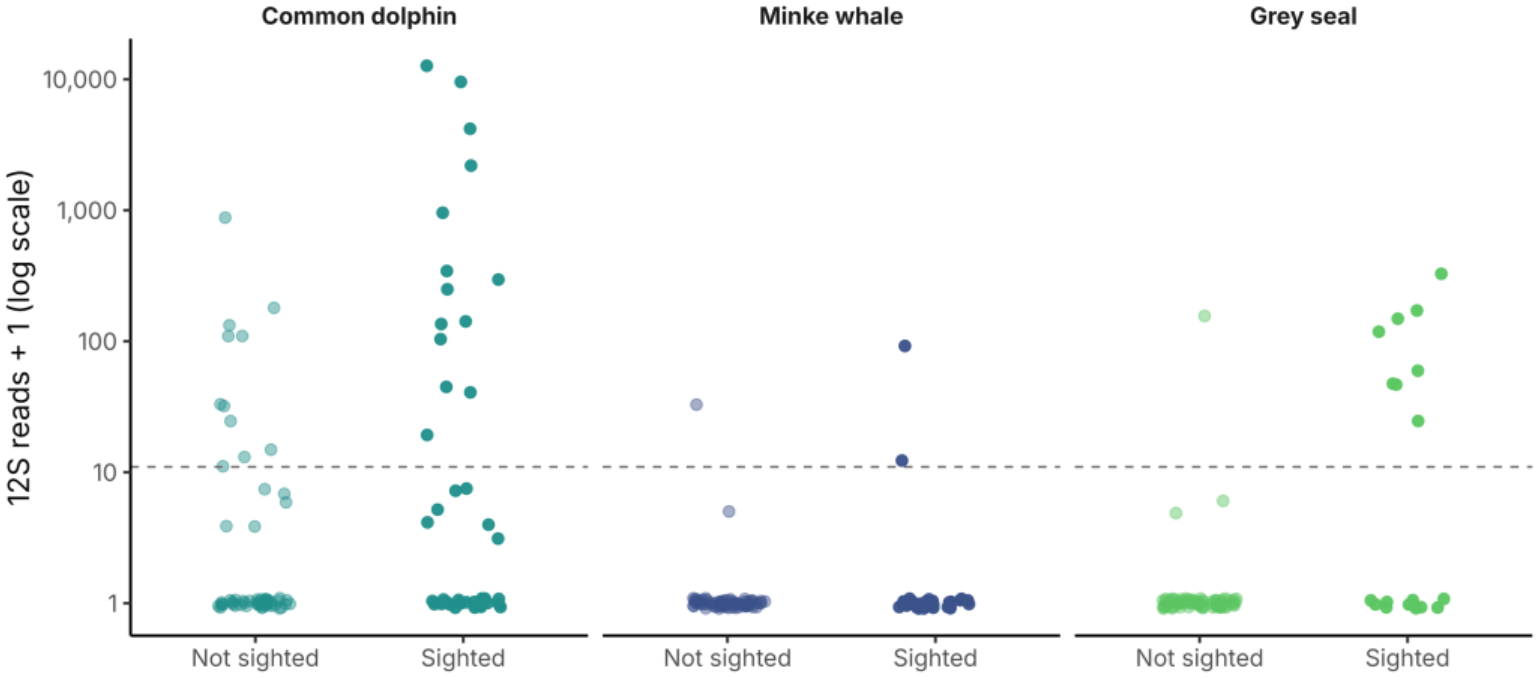
12S reads of marine megafauna faceted by observational detections. Read counts are shown for common dolphin, minke whale, and grey seal-associated eDNA samples collected with and without a direct sighting of each species. Reads are shown on a log scale as reads + 1. Dashed line shows the detection threshold of 10 reads.

**Figure 5.**
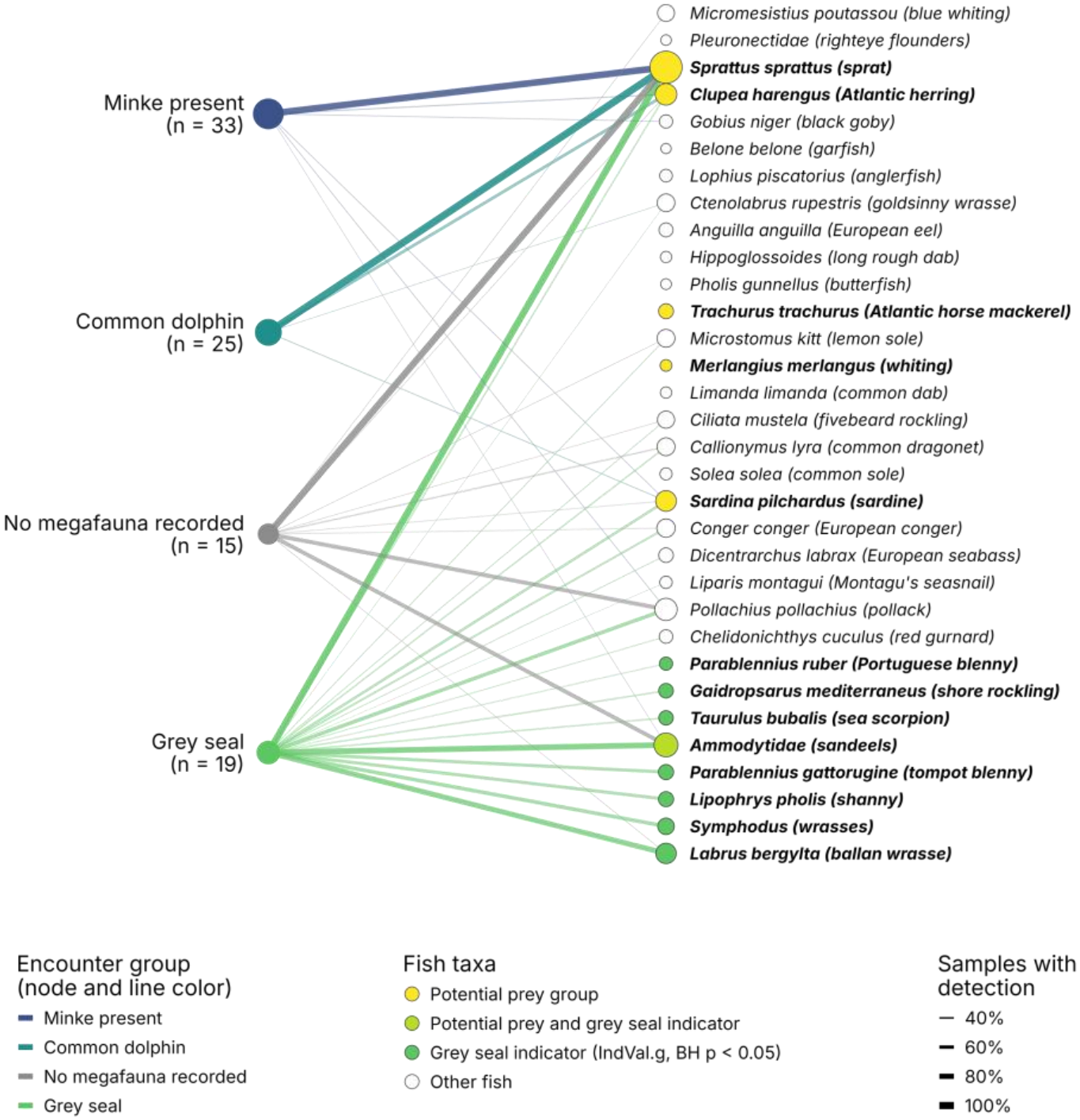
Bipartite network showing co-occurrence of fish with marine mammal species. Node and line colors indicate species encounter groups. Lines connect a marine mammal with a fish taxon detected in ≥30% of that group’s eDNA samples, and line width represents detection frequency. Fish node size reflects overall detection frequency, and the color indicates potential prey groups.

Eight taxa were significant seasonal indicators (16S marker; BH p < 0.05; Fig. 2a), six of which remained significant when whole sampling days were permuted (BH p = 0.024–0.037; Supporting Table 11). Spring (April–May, n = 12 samples) was characterized by blue whiting (*Micromesistius poutassou*, IndVal = 0.68), pollack (*Pollachius pollachius*, 0.68), sandeels (Ammodytidae, 0.62), goldsinny wrasse (*Ctenolabrus rupestris*, 0.59), anglerfish (*Lophius piscatorius*, 0.54), and common dab (*Limanda limanda*, 0.49), although sandeels and goldsinny wrasse were not significant under whole-day permutation (BH p = 0.059 and 0.085). Autumn (September–November, n = 25) was characterized by fivebeard rockling (*Ciliata mustela*, 0.70) and European eel (*Anguilla anguilla*, 0.58), with Atlantic horse mackerel (*Trachurus trachurus*, 0.51) just above the significance threshold (BH p = 0.057). No taxa significantly characterized summer (June–August, n = 55). Seasonal trends in prey groups were weaker (Fig. 2b; Table 1; Supporting Table 15). No prey group showed a significant effect of day of year, distance to shore, or encounter group in the binomial GAMs after BH correction (day of year BH p ≥ 0.22; encounter group BH p ≥ 0.25; *Trisopterus* not estimable). When whole sampling days were permuted, the seasonal decline in sandeel detections was significant (BH p = 0.024), whereas seasonal changes in whiting, Atlantic horse mackerel, and *Trisopterus* were marginal (BH p = 0.068–0.069).

**Table 1.** Seasonal trends in the detection of potential prey groups with the 16S marker (n = 92). Binomial GAMs included smooth terms for day of year and log10 distance to shore, encounter group as a fixed effect, and sampling day as a random effect. P-values were adjusted with BH across the five prey groups with estimable p-values (*Trisopterus* spp.: complete separation) and, for values in parentheses from permuting whole sampling days, across all six. Sprat was detected in 88 of 92 samples and was analyzed as an eDNA index instead (Fig. 2c).

| **Prey** | **Samples with detection** | **Day of year, p (BH; whole-day)** | **Distance to shore, p (BH)** |
|---|---|---|---|
| sprat | 88 | not modeled | not modeled |
| Atlantic herring | 39 | 0.22 (0.20) | 0.67 |
| sardine | 35 | 0.97 (1.00) | 0.45 |
| sandeels | 43 | 0.22 (0.024) | 0.70 |
| Atlantic horse mackerel | 18 | 0.22 (0.069) | 0.95 |
| whiting | 11 | 0.22 (0.068) | 0.45 |
| *Trisopterus* spp. | 11 | not estimable (0.068) | not estimable |

Sprat was detected in 94% of samples, but its share of fish reads changed with season (beta GAM, day of year p = 0.019) and differed among encounter groups (p = 0.040), but not with distance to shore (p = 0.68; Fig. 2c). The seasonal effect was supported by a binomial GAMM of sprat versus other fish reads (p = 0.009) but was weaker when samples at the index boundaries were removed (p = 0.45) or when whole sampling days were permuted (p = 0.080; Supporting Table 16). Sprat had a median of 2–3% of fish reads in April and May and approximately 50% from June through September, except in August (median 53% in June, 49% in July, 17% in August, 55% in September; Supporting Table 12). Taxa per sample increased with fish reads (Spearman ρ = 0.33) and decreased with the share of fish reads with sprat (ρ = −0.41), but detections remained less frequent in summer months after both were accounted for (binomial GLM, p < 0.05; Supporting Figure 5).

### 3.3 Complementarity of 12S and 16S

In the 88 samples retained by both markers (after processing), 116 fish taxa were detected: 60 by both markers, 40 by 16S only, and 16 by 12S only (Fig. 3a; Supporting Table 9). At family level, the markers jointly detected 35 families and 6 were detected by 16S and 4 by 12S only, respectively. 16S detected more taxa per sample than 12S (median 8 vs. 4; paired Wilcoxon V = 64.5, p < 0.05), with a median of 3 taxa shared per sample. The difference remained when both markers were subsampled to the same number of fish reads in each sample (median: 8 vs. 4 taxa across 200 iterations; Supporting Figure 7). Where both markers detected the same taxon in a sample, the share of fish reads assigned to that taxon was strongly correlated between markers (Spearman ρ = 0.81; 340 sample–taxon pairs, 54 taxa, 85 samples). Estimated total richness (Chao2) was 91 taxa for 12S, 118 for 16S, and 133 for both markers combined. Of 56 taxa detected in >5 samples, 22 were detected more often by one marker (McNemar, BH p < 0.05). Twenty were detected more with 16S including *Clupeidae* (17 with 16S only, 1 with 12S only), pollack (22, 3, respectively), blue whiting (19, 1), sandeels (17, 2), sardine (20, 4), and European conger (20, 3). Two taxa associated with 12S–*Ciliata septentrionalis* (15, 0) and *Trisopterus minutus* (11, 0)–were never detected by 16S (Supporting Table 17). Atlantic mackerel was also detected more frequently by 12S (11, 2) though not significantly (BH p > 0.05). Neither marker’s taxon accumulation curve reached an asymptote (Fig. 3b).

### 3.4 Megafauna and feeding observations

Common dolphins were the most frequently encountered megafauna (42 of 103 samples, 25 of 40 sampling dates; Table 2), followed by minke whales (33 samples, 20 days), and grey seals (19 samples, 17 dates). Seventeen samples were collected during mixed-species events, mostly with minke whales and common dolphins (15 samples, including 2 with fin whales). Other species were rarely recorded, and there were 15 instances in which no megafauna was recorded as present.

**Table 2.** Occurrence of marine megafauna observed throughout the sampling period.

| **Species** | **Samples recorded (of 103)** | **Sampling days (of 40)** | **Alone** | **In mixed encounters** |
|---|---|---|---|---|
| Common dolphin (*Delphinus delphis*) | 42 | 25 | 27 | 15 |
| Minke whale (*Balaenoptera acutorostrata*) | 33 | 20 | 18 | 15 |
| Grey seal (*Halichoerus grypus*) | 19 | 17 | 17 | 2 |
| Basking shark (*Cetorhinus maximus*) | 4 | 3 | 4 | 0 |
| Harbour porpoise (*Phocoena phocoena*) | 3 | 3 | 1 | 2 |
| Bottlenose dolphin (*Tursiops truncatus*) | 3 | 2 | 3 | 0 |
| Fin whale (*Balaenoptera physalus*) | 2 | 2 | 0 | 2 |
| Risso’s dolphin (*Grampus griseus*) | 1 | 1 | 1 | 0 |

Samples were therefore grouped as “Minke present” (n = 33 in which only minke whales were sighted or with common dolphin and/or fin whale), “Common dolphin only” (n = 27, of which 25 were retained for 16S), “Grey seal” (n = 19 including two with harbour porpoise), and “None recorded” (n = 15). Nine remaining samples with basking shark, bottlenose dolphin, harbour porpoise, and Risso’s dolphin, were represented with < 5 samples and therefore excluded from predator group comparisons. Grey seal encounters occurred close to shore (median 600 m, IQR 554–653 m), as did samples with no megafauna recorded (475 m, 393–1,447 m). Minke whale and common dolphin events were further offshore (medians 2,546 and 2,607 m; Supporting Figure 6). 12S marine mammal eDNA detections matched recorded observations partly (Fig. 4). Grey seal DNA was detected in 8 of 19 samples (42%), common dolphin in 14 of 42 samples (33%), and minke whale in 2 of 33 samples (6%). In samples collected without explicit observations of the marine megafauna, grey seal was detected in 1 sample, common dolphin in 10, and minke whale in 1 (detection: ≥10 reads and ≥0.1% of vertebrate reads; Supporting Table 19).

In the same model (Section 3.2), after accounting for day of year and distance to shore, fish communities differed among encounter groups (PERMANOVA R² = 0.067, F = 2.35, p < 0.05, n = 92), and this difference remained when labels were permuted only within sampling days (p < 0.05), when only single-species encounters were used, and when one sample per day was used (median R² = 0.112; Supporting Table 13). Dispersion also differed among encounter groups (F = 5.45, p < 0.05). Pairwise comparisons showed that the difference was driven mainly by eDNA samples collected around grey seals (Table 3; Supporting Table 14): grey seal samples differed from minke-present samples under within-day permutation (BH p = 0.012) and marginally from common-dolphin-only samples (BH p = 0.045), whereas no other pair of groups differed.

**Table 3.** Pairwise PERMANOVA comparisons of fish communities between marine megafauna species encounters. The PERMANOVA comprised 16S presence/absence detections with a Jaccard dissimilarity and 999 permutations. Each model included day of year, day of year², and log10 distance to shore before encounter group. Within-day tests permuted encounter-group labels only among samples from the same day. “None recorded” refers to samples with no megafauna recorded.

| **Comparison** | **R<sup>2</sup>** | **p (BH)** | **p (BH) within day** |
|---|---|---|---|
| Grey seal vs. none recorded | 0.088 | 0.002 | 0.24 |
| Grey seal vs. minke present | 0.064 | 0.002 | 0.012 |
| Grey seal vs. common dolphin only | 0.060 | 0.002 | 0.045 |
| Common dolphin only vs. none recorded | 0.036 | 0.095 | 0.88 |
| Minke present vs. none recorded | 0.027 | 0.16 | 0.11 |
| Minke present vs. common dolphin only | 0.014 | 0.53 | 0.88 |

Eight taxa were significant indicators of grey seal encounters (BH p < 0.05), all inshore or rocky-shore fish: ballan wrasse (*Labrus bergylta*, IndVal = 0.64), shanny (Lipophrys pholis, 0.64), tompot blenny (*Parablennius gattorugine*, 0.64), *Symphodus* (0.64), sandeels (0.58), long-spined sea scorpion (*Taurulus bubalis*, 0.49), shore rockling (*Gaidropsarus mediterraneus*, 0.48), and Portuguese blenny (Parablennius ruber, 0.47). Ballan wrasse, shanny, and tompot blenny remained significant when labels were permuted within sampling days (BH p = 0.021; Supporting Information S9). No taxa were significantly associated with minke whale or common dolphin samples. Within minke whale and common dolphin encounters (41 with feeding recorded and 17 without), communities differed with feeding (R² = 0.026, p < 0.05), but this was not significant once megafauna species labels were permuted within sampling days (p = 0.07).

## 4. Discussion

Environmental DNA sampling off the Irish coast detected a clear pattern in fish communities throughout the season. Distinct seasonal patterns were seen in indicator taxa with blue whiting, pollack, anglerfish, and common dab associated with spring, and fivebeard rockling and European eel with autumn. Sprat, a likely prey species of minke whale and common dolphins (target species for this study), was detected in almost every sample, and its genomic signals increased from June through September. This reflects the period in which cetaceans are more commonly observed throughout the study area, indicating sprat as a widely available potential prey source (Gilles et al., 2019; O’Brien et al., 2009). When accounting for the proximal megafauna during sampling, grey seal encounters differed from that of other marine mammals (whales and dolphins) as they occurred over inshore, rocky habitats. 16S yielded the highest quality of detections, particularly of fish, retaining more samples after data processing, more taxa of fish, and higher resolution of species. However, 12S did account for all marine mammal detections throughout the study period, though these detections were relatively uncommon when considering the close sample collection to the animals. Overall, these results describe the co-occurrence of fish communities with marine megafauna in an understudied region and emphasize the effectiveness of opportunistic eDNA sampling for coastal monitoring and subsequent management efforts.

### 4.1 Temporal patterns in the coastal fish community

Fish communities off Baltimore Harbour changed throughout the sampling season, with distinct assemblages in April and May (spring) and September through November (autumn). The spring indicators coincide with known spawning and migration periods of fish throughout Irish coastal waters. Blue whiting, one of the most frequently detected taxa in the spring season, is known to spawn in March and April along the shelf edge and banks west of the British Isles and Ireland (Gastauer et al., 2016; Heino and Godø, 2002). Juvenile fish concentrate in shallow areas along the shelf edge, and the species approaches surface waters during diel vertical migrations. Because blue whiting is primarily a shelf-associated and mesopelagic species, its coastal detection in spring may reflect inshore movement of young fish or DNA transported onshore around the spawning period, rather than resident adults. Sandeels were detected in every May sample before their detections declined throughout summer, which is consistent with their known emergence from sediments to feed in the water column during late spring and summer months (O’Kane et al., 2026). Sandeels were reported in this study at family level, and due to the *Ammodytidae* species occurring in Irish waters spawning at different times of the year, this seasonal pattern may combine several species with different temporal behavioral trends (Bunn et al., 2004). Detections of herring declined from spring through autumn, though this trend was not significant. Celtic Sea herring comprise autumn and winter spawning periods that share spawning grounds and summer feeding locations, and juveniles spawned in the Celtic Sea disperse during their first year (Brophy and Danilowicz, 2002; Burke et al., 2008). The low autumn detection rates in this region therefore suggest that autumn spawning aggregations are likely outside of the sampled area rather than that herring were absent regionally (Cunnington et al., 2024).

Autumnal indicator species reflect migratory and coastal fish species patterns. For example, European eel was detected in every October and November sample, matching the seaward migration of silver eels in the west of Ireland between August and November. This migration has advanced about one month since the 1970s (de Eyto et al., 2022). Also, fivebeard rockling is common on the west coasts of Irish rocky shores and spawns offshore in winter and spring, so the increase in their detections from September onward may precede winter spawning (Kingston et al., 1999). Atlantic horse mackerel detections also tended to increase in autumn, consistent with the defined nursery areas that this species has occupied across the western waters of the UK and Ireland (Heath et al., 2012). Sprat, on the other hand, persisted throughout the season, and its share of fish reads increased from spring to autumn. Sprat have historically spawned in late spring and summer, and their larvae have been recorded in shallow coastal waters by late April in the Irish Sea, so the rising relative abundance is consistent with recruitment of young sprat during summer months (Bunn et al., 2004).

Overall, these patterns identify the fish community assemblages off Baltimore Harbour within a broader context of climate driven change. Water temperatures in southwest Irish bays range from about 9 °C in March to 14.5–16 °C in June and September, and the phenology and distribution of fish around the UK and Ireland are vulnerable to these temperature shifts (Cheryl et al., 2024). Warm water species have been increasing in the north and west coasts of Ireland, including sardines–which were detected throughout the season in eDNA samples–and highly mobile species, such as mackerel and blue whiting, are expected to show the most distinct shifts in their distribution (Heath et al., 2012). Sandeel, which is affiliated with a sandy sediment environment, is particularly vulnerable to warming and therefore a key indicator species for the region (Henriksen et al., 2021). While a single sampling year cannot definitively detect such trends, it provides a seasonal baseline against which future eDNA surveys can be compared.

### 4.2 Multiple metabarcoding markers

Across the samples analyzed with both markers, 16S identified twice as many fish taxa per sample as 12S, and of the 116 taxa detected overall, 40 were detected exclusively with 16S and 16 with 12S. Estimated richness was likewise higher for 16S, and combining the markers increased the estimate further. This contrasts with freshwater comparisons, in which 12S primers detected more fish taxa than 16S (Zhang et al., 2020) or the two markers performed similarly (Sard et al., 2019; García-Machado et al., 2023), but agrees with marine and estuarine studies in which 16S primer sets recovered more fish species than MiFish 12S (Kumar et al., 2022; Roblet et al., 2024). Off Portugal, for example, using 12S alone would have missed 36% of the species detected with both markers, including blue whiting (Ferreira et al., 2024), which was also detected more often with 16S here. The advantage of 16S was not explained by sequencing depth, as it persisted when 16S reads were subsampled to the 12S depth of each sample (Supporting Figure 7). Instead, several features of seawater samples are likely to favor 16S. eDNA degrades quickly in seawater, and shorter fragments persist longer and are amplified more reliably than longer ones (Jo et al., 2017), and the 16S amplicon (∼68 bp after primer trimming) is less than half the length of the MiFish amplicon (∼172 bp). Where fish DNA is scarce relative to microbial DNA, MiFish primers also co-amplify bacterial 16S rRNA, reducing the number of fish reads (Kumar et al., 2022; Stoeckle et al., 2022, 2024). In this study, co-amplification was visible on agarose gels during library preparation and accounted for most 12S reads in many samples, which reduced the effective sequencing depth for fish. Marker performance therefore depends not only on primer design, but also on how sample conditions, such as DNA degradation and microbial load, interact with amplicon length and primer specificity.

Yet, there are more chances for a primer’s shortfalls to occur during the laboratory handling and, most importantly, species detection via sequence databases. Co-amplification of non-target taxa has been reported for MiFish and other fish primers (Kumar et al., 2022; Shu et al., 2021; Zhang et al., 2020), although this shortfall has not been observed in all systems and warrants further investigation. The reference databases used for taxonomic assignment further created a monitoring bottleneck prior to any statistical analyses being performed. Sprat and herring differ by only two base pairs in the 12S fragment, so clupeid detections were ultimately combined, and similar limitations affect other closely related coastal fish. Two divergent sand smelt sequences could not be attributed to species because of historical misidentification in reference databases, which supports keeping *Atherina* at genus level (Cunnington et al., 2024). The two 12S-only taxa with significant differences, *Ciliata septentrionalis* and *Trisopterus minutus*, are also likely to reflect incomplete 16S reference coverage rather than true absences, as their 12S sequences were distinct from those of their congeners and the two markers did not differ at genus level (Supporting Information S11). A synthesis of mock community studies found that species identification accuracy was substantially higher with local, curated reference databases than with public repositories (median true positive rate 100% vs. 86.7%; Kachiprath et al., 2026), and incomplete 12S and 16S reference coverage has been shown to cause failed or incorrect assignments in Northeast Atlantic fish (Ferreira et al., 2024).

Despite the more effective fish detection performance of 16S, the two markers did exhibit complementarity. 12S accounted for all marine mammal detections, and mackerel tended to be detected more often with 12S. Using two markers also provides internal replication, increasing confidence in detections and read-based relative abundances shared by both markers, which were strongly correlated in this study (Section 3.3). It also allows one marker to refine identifications where the other resolves only to genus (Sard et al., 2019). Thus, no single primer set detects the full composition of a fish community, especially in a diverse coastal region, and multi-marker approaches consistently recover more species than single markers. For routine monitoring, a tiered design could use 16S as the core fish marker and apply 12S or a mammal-targeted assay to samples in which marine mammal detection is a priority.

### 4.3 Interpreting detections near marine megafauna

Fish detections from eDNA near marine megafauna should be interpreted cautiously as co-occurrence rather than evidence of consumption. Establishing what each predator consumes requires independent diet data, such as stomach contents from stranded animals, fecal metabarcoding, stable isotopes, and/or published diet studies. The distinct grey seal fish assemblages can either represent their true prey species or it could reflect where seals were encountered, which was often closest to shore (median 600 m, compared with about 2.5 km for minke whales and common dolphins), and the indicator taxa were littoral and reef-associated fish, including ballan wrasse, shanny, tompot blenny, Symphodus wrasses, sea scorpion, and shore rockling. These species are characteristic of west-coast Irish shores, and similar species group together on rough, high-energy grounds throughout the Celtic Sea (Fincham et al., 2020).

Sandeels were a grey seal indicator species and were detected far more often close to shore. Grey seals, harbour seals, and minke whales have all been recorded as feeding intensively on sandeels (Pierce et al., 2004; Kavanagh et al., 2010; Gosch et al., 2019), which depend on medium to coarse sand and remain within about 10 km of their night-time sediment habitat while feeding (Wright et al., 2000, 2019), so detection near seals may reflect sandy patches close to shore within the seals’ foraging range. Grey seals also take larger demersal and predatory fish (e.g., Gosch et al., 2019). Fish composition did not differ between the minke whale and common dolphin groups. Both were sampled a similar distance offshore, in the same water mass, where sprat and herring were widespread. This is consistent with both predators drawing on a shared pelagic prey field, although eDNA alone cannot show that they do. Direct detection of the megafauna themselves was limited: grey seal DNA was recovered in 8 of 19 seal encounters, common dolphin DNA in 14 of 42 dolphin encounters, and minke whale DNA in only 2 of 33 minke encounters. These rates likely reflect the short persistence and rapid dilution of eDNA combined with the large amount of fish present during feeding events. Detections were further limited by the 12S assay itself as the MiFish primers were designed for fish and do not match the priming sites of all marine mammals perfectly, thereby reducing amplification efficiency for the target megafauna (Ushio et al., 2017). Bacterial co-amplification also encapsulated a large share of reads in samples, with non-fish reads exceeding 50% in 28 of 103 samples, further reducing the sequencing depth available for marine mammal detection.

### 4.4 Limitations and recommendations for future studies

Though this study included several robustness checks, a few limitations should be considered when interpreting the results presented herein. Sampling effort was uneven across months, with only six samples in October and November combined, and was restricted to a single year. Further, feeding behavior was recorded only for minke whales and common dolphins, not for grey seals. Samples collected on the same day are not independent, which was addressed with day-level random effects and whole day block permutations, but still limits the effective sample size. PCR batch was also partly confounded with season, although the seasonal effect remained within the first batch alone (Supporting Table 10). Distance to shore and encounter group were also partly confounded, as grey seals were encountered nearshore, so the separate contributions of habitat and predator identity cannot be fully disentangled. Significant differences in multivariate dispersion among months and encounter groups also indicate that the PERMANOVA results may partly reflect differences in within-group variability, alongside differences in community composition. Read abundance is an imperfect proxy for biomass across species, and rare species are detected in fewer samples, so the absence of low-abundance taxa should be interpreted cautiously. No field or extraction blanks were collected, so contamination introduced during sampling, filtration, or extraction could not be assessed, although PCR controls were included and conservative detection thresholds were applied. Future studies could add a mammal targeted metabarcoding assay with blocking primers to improve marine mammal detection, recognizing that blocking sequences effectively reduce non-target amplification, but can slightly reduce detection of target taxa (Rojahn et al., 2021). Species-specific qPCR or similar targeted assays could confirm key detections (Harper et al., 2018), and a curated regional reference library for Irish coastal fish and marine mammals would likely improve taxonomic assignment for both markers though it would require substantial effort for design and upkeep (Keck et al., 2023).

### 4.5 Implications for monitoring

Opportunistic sampling from whale-watching vessels provides a low-cost platform for repeated coastal eDNA collection, building on its use for cetacean detection (Rodriguez et al., 2025a) and for multi-trophic biodiversity monitoring (Rodriguez et al., in preparation; Barbaccia et al., 2025; García Ovide et al., 2026). Extending sampling across multiple years and seasons would allow interannual variation to be separated from within-season variation, and repeat visits should prioritize the months and locations identified here as most variable. Reference samples collected at the same times away from megafauna, feeding events, and flukeprints would help distinguish widespread fish detections from patterns specific to feeding encounters, while field blanks would allow contamination during sampling to be assessed. Plankton net sampling could add information on early life stages, given that multi-marker metabarcoding of ichthyoplankton identifies far more species than morphological identification (von Ammon et al., 2023). Finally, pairing eDNA sampling with *in situ* temperature measurements would allow climate-related shifts in timing to be tested directly, which is particularly relevant given the increasing frequency of marine heatwaves along Ireland’s west and southwest coasts.

## 5. Conclusions

The results presented emphasize that opportunistic eDNA sampling from whale-watching vessels can resolve a clear seasonal pattern in a coastal fish community. Spring assemblages, characterized by blue whiting, pollack, anglerfish, and common dab, gave way to autumn assemblages characterized by fivebeard rockling and European eel, while sprat remained widely available throughout the season. Fish assemblages around grey seals reflected the nearshore rocky habitat where seals were encountered, whereas minke whales and common dolphins shared a similar pelagic fish assemblage further offshore. The two metabarcoding markers were complementary, with 16S providing broader and better-resolved fish detection, while 12S captured marine mammals. Repeated over multiple years, this approach could provide a cost-effective baseline for tracking prey availability for marine megafauna as Irish coastal waters continue to warm.

## Supporting information

Supporting Information workbook

## Acknowledgments

The authors are very grateful to Dr. Nic Slocum, JJ Cotter, and all at Whale Watch West Cork for facilitating the sample collection for this work. The authors also acknowledge the efforts of the eWHALE team. The authors wish to pay tribute to Lorenzo De Bonis, who designed this study, carried out the fieldwork and sampling, and led the preliminary analyses and data curation as part of his PhD research, but tragically passed away before its completion. This work is dedicated to his memory.

## CRediT authorship contribution statement

Lorenzo De Bonis: Conceptualization, Methodology, Investigation, Formal analysis, Data curation, Project administration. Lauren Rodriguez: Conceptualization, Methodology, Formal analysis, Software, Validation, Visualization, Data curation, Writing – original draft, Writing – review & editing. Eileen Dillane: Investigation, Methodology, Data curation, Writing – review & editing. Emer Rogan: Conceptualization, Supervision, Funding acquisition, Writing – review & editing. Thomas Reed: Supervision, Data curation, Resources, Writing – review & editing. Belén Carro: Investigation, Formal analysis, Data curation, Writing – review & editing. Bettina Thalinger: Funding acquisition, Supervision, Writing – review & editing.

## Funding

This research, which is part of the eWHALE project, was funded by Biodiversa+, the European Biodiversity Partnership under the 2021–2022 BiodivProtect joint call for research proposals, co-funded by the European Commission (GA No. 101052342), with contributions from the national funders Environmental Protection Agency and National Parks and Wildlife Service in Ireland. Additionally, this research was funded in part by the Austrian Science Fund (FWF) [doi:10.55776/I6389]. For open access purposes, the author has applied a CC BY public copyright licence to any author accepted manuscript version arising from this submission.

## Declaration of competing interest

Belén Carro is employed by AllGenetics & Biology SL, which carried out the sequencing and bioinformatic processing. The other authors declare no competing interests.

## Data availability

Raw sequence reads are available from the NCBI Sequence Read Archive under BioProject PRJNA1585403. Sample metadata, processed read tables, R code, and Python scripts needed to reproduce all analyses and figures are available at https://github.com/laurenrodriguez/baltimore-fish-eDNA (release v1.0-preprint).

## Declaration of generative AI and AI-assisted technologies in the manuscript preparation process

During the preparation of this work the authors used Claude (Anthropic) to assist with R code for statistical analyses and figures. After using this tool, the authors reviewed and edited the content as needed and take full responsibility for the content of the published article.

## Notes

https://www.ncbi.nlm.nih.gov/bioproject/PRJNA1585403

https://github.com/laurenrodriguez/baltimore-fish-eDNA

### Competing Interest Statement

Belen Carro is employed by AllGenetics & Biology SL, which carried out the sequencing and bioinformatic processing. The other authors declare no competing interests.

