## Supporting Information for "Temporal variation in coastal fish assemblages and potential prey of marine mammals around Baltimore Harbour, Ireland, revealed by multi-marker environmental DNA metabarcoding"

Full-length versions of supporting tables (1-19) and additional tables are provided in the accompanying workbook (suppinfo_tables.xlsx) and are referred to as "workbook sheet" with the sheet number. Data and code to reproduce all analyses and figures are available at https://github.com/laurenrodriguez/baltimore-fish-eDNA

#### Supporting Methods

##### S1. Metabarcoding markers and PCR conditions

Two mitochondrial markers were amplified: a ~172 bp fragment of the 12S rRNA gene with the MiFish-U primers (Miya et al., 2015) and a ~68 bp fragment of the 16S rRNA gene with the Fish16S primers (Shaw et al., 2016) (Supporting Table 1).

##### S2. Sequence processing, read thresholds, PCR controls

Marker-specific processing reflected amplicon length: 12S reads were truncated at 119 bp (forward) and 113 bp (reverse), so that target amplicons merged while longer bacterial off-target products did not. 16S reads were not truncated, and adapter dimers were retained at the trimming step to avoid losing genuine short amplicons.

For each marker, the highest read count of each ASV across the two PCR controls was subtracted from that ASV in every sample. Controls contained few reads: 0–213 in total and at most 11 fish reads (Supporting Table 2). No field or extraction blanks were collected, so contamination introduced before PCR could not be assessed. Within a sample, a fish ASV was considered detected when it had ≥10 reads and ≥0.1% of that sample’s fish reads. A sample was retained for a marker when it kept ≥500 fish reads after these steps. A fish-read threshold was used instead of rarefaction-curve saturation because all analyses use presence/absence of fish taxa, whereas the provider’s saturation curves include non-target ASVs and depend on the chosen maximum depth. Rarefaction of the provider's unfiltered read tables showed that fish ASVs saturated at much lower depth than all ASVs (median reads to reach 90% of a sample's ASVs: 12S, 129 for fish vs. 760 for all ASVs; 16S, 2,035 vs. 13,362), and the last 10% of reads added less than one ASV in every sample (Supporting Figure 2). Marine mammal ASVs (12S) were considered detected with ≥10 reads and ≥0.1% of the sample's vertebrate (fish and mammal) reads, and were assessed in all 103 samples. Reads and fish ASVs per sample are summarized in Supporting Table 3.

Samples were amplified in two PCR “batches” that follow the sampling calendar: “batch A” (samples collected 20 April–3 September) and “batch B” (4 September–2 November). Batch B samples had lower and more variable 16S fish-read counts (Supporting Figure 1), so batch is potentially confounded with autumn; seasonal and encounter analyses were therefore also repeated within batch A (Supporting Methods S5).

##### S3. Manual review of taxonomic assignments

Every fish ASV was reviewed by hand after BLASTn lowest-common-ancestor assignment against core_nt. Five rules were applied: (1) assignments were kept when the species is recorded in the Northeast Atlantic and the marker resolves it, (2) genus-level or “environmental sample” hits were renamed to species when only one species of that genus occurs in the region, (3) non-regional species names were moved to the lowest rank that remained plausible, (4) taxa that a marker cannot separate were grouped, and (5) likely contaminants, and implausible taxa were removed. In total, 157 12S and 341 16S fish ASVs were kept as they were assigned. All changed assignments are listed in Supporting Table 4. Freshwater and diadromous species with regional records (e.g. *Perca fluviatilis*, *Phoxinus phoxinus*, *Salmo trutta*, *S. salar*) were kept, as river input to coastal water is possible. For 12S, ASVs were additionally assigned with MitoFish via Mitohelper (Iwasaki et al., 2013; Lim and Thompson, 2021). The full ASV-level table (BLASTn and MitoFish assignments, accepted taxon, decision, and comparison unit) is described in Supporting Table 5.

#### S4. Discrimination of sprat and herring

All clupeid ASVs were aligned with complete mitochondrial genomes of *Clupea harengus* (KC193766, KC193728, KC193704) and *Sprattus sprattus* (NC_009593, MN122923) across each marker’s amplified region after primer removal, and pairwise differences were counted (Supporting Table 6). 16S separated the two species, where 12S did not. Sprat and herring were therefore analyzed with 16S only, and 12S clupeid detections were reported as *Clupea/Sprattus*. In the paired marker comparison, a 12S *Clupea/Sprattus* detection was counted as matching a 16S sprat or herring detection in the same sample.

#### S5. Robustness analyses

The main community analyses used a single PERMANOVA of the 92 samples collected in the four main encounter groups, with day of year, day of $year^2$, log10 distance to shore, and encounter group as terms, each tested after accounting for the others. Samples collected on the same day likely shared water conditions and location and were therefore not fully independent. To account for this, each community analysis was repeated with permutations that respected sampling day. Effects of day of year, which is constant within a day, were tested by permuting whole sampling days: each day's samples kept their date together, and dates were reassigned among days. Effects of megafauna group and feeding, which vary within days, were tested by permuting species labels only among samples collected on the same day. Pseudo-F statistics were computed with the same model terms as the main PERMANOVAs (Anderson, 2001), using 999 permutations. Each PERMANOVA was also repeated on 200 random selections of one sample per day. Indicator analyses were repeated under the same permutations, with Benjamini–Hochberg correction (Benjamini and Hochberg, 1995). Homogeneity of multivariate dispersion was tested with betadisper (Anderson, 2006).

To test whether the seasonal pattern depended on this subset, the seasonal model was also fitted to all 101 retained 16S samples without encounter group. In this dataset, a model-based test was also run: a binomial GLM was fitted to each taxon in >10% of samples (n = 32), and the summed likelihood-ratio statistic for day of year (linear and quadratic, after distance to shore) was compared with 999 permutations in which whole sampling days were reassigned (Wang et al., 2012). Seasonal models were refitted after excluding grey seal encounters or October–November, within PCR “batch A” only, without sprat, and with taxa present in >5% of samples. To separate season from location, samples were assigned to ~1.5 km and ~3 km grid cells, and the seasonal model was refitted on cells sampled in every season. The per-sample relative read threshold was varied (none, 0.05%, 0.1%, 0.2%) while keeping the 10-read minimum. The relationship between taxa per sample, total fish reads and sprat’s share of fish reads was examined with Spearman correlations and a binomial GLM of taxon detections including season, log fish reads, and sprat share.

Prey GAMs in the main analysis (n = 92) included encounter group as a fixed effect, and the same models without encounter group were also fitted to all 101 retained samples. Whiting (16S) and *Trisopterus* spp. (either marker) were included as potential prey groups in addition to sprat, herring, sardine, sandeels, and Atlantic horse mackerel. Prey GAMs were checked with k-index tests, concurvity, and randomized quantile residuals (Dunn and Smyth, 1996). As the day random effect is confounded with day of year, prey trends were also tested by permuting whole days in GAMs without the random effect (likelihood-ratio statistic, 999 permutations). The sprat eDNA index was refitted with alternative treatments of values at 0 and 1, without boundary samples, and as a binomial GAMM of sprat versus other fish reads with an observation-level random effect.

For the marker comparison, each pair of samples was subsampled without replacement to the lower fish-read count of the two markers (12S in all 88 pairs), detection thresholds were reapplied, and subsampling was repeated 200 times (Supporting Figure 7), and taxa were also compared at genus level, with *Clupea/Sprattus* as one unit. Genus- and family-level assignments were analyzed as separate taxa; the effect of removing them where a lower-rank member was detected in the same sample was also tested.

Agreement in relative read signal between markers was tested with Spearman correlations of each taxon's share of fish reads in samples where both markers detected it, across all taxon–sample pairs, for each taxon detected by both markers in at least eight samples, and within samples sharing at least four taxa.

### Supporting Results

#### S6. 2023 pilot: co-amplification and marine mammal reads

Six Baltimore samples collected in August–October 2023 (B2W, B3W, B5W–B8W) were sequenced with 12S in a pilot run shared with 10 Shannon Estuary samples (pilot data were not used in any analysis). The pilot already showed two features of the 2024 data presented herein: first, bacterial-length products (254–258 bp) outnumbered vertebrate-length products (180–200 bp; 1,125,333 vs. 551,330 reads), and made up 18–98% of reads in the Baltimore samples (Supporting Table 7). Second, marine mammal reads did not consistently match sightings: the recorded species was detected in two of five samples with sightings (fin whale in B7W, common dolphin in B8W), minke whale DNA was absent from B8W, and humpback whale DNA was found in B2W, where no animal was seen. In a second 12S run, B6W also gave 1,561 reads assigned to a beaked whale, consistent with the “Nbw” field code if this denotes northern bottlenose whale. Both feeding events with sprat detections had sprat as the dominant fish (B5W, B8W).

#### S7. Sample retention, reads, and taxa by marker

Of the 103 samples, 90 were retained for 12S and 101 for 16S (Supporting Table 3). Eight of the 13 failed 12S samples had no fish reads left after filtering and the other five kept 12–478; the two failed 16S samples kept 133 (B87W) and 0 (B89W). All 12S failures came from June–September, seven of them from September, so 12S under-represents late summer (Supporting Table 8). Both markers passed in 88 samples, which were used for all paired comparisons. After filtering, 12S detected 76 fish taxa and 16S 103 (Supporting Table 9).

#### S8. Robustness checks of seasonal patterns

In the main model ($n = 92$ samples, 40 days), day of year explained 9.3% of the variation in 16S fish assemblages after distance to shore and encounter group ($p = 0.001$ under free and whole-day permutation), whereas distance to shore explained less than 1% once encounter group was included ($p = 0.54$), as grey seals were encountered closest to shore (Supporting Table 10). In all 101 retained samples without encounter group, the seasonal effect was the same under free (shuffle with no restrictions) and whole-day permutation ($R^2 = 0.089$ after distance to shore, $p = 0.001$; 40 days) and held across all subsets ($R^2$ 0.076–0.114; Supporting Table 10). The model-based test gave the same result (summed likelihood ratio = 301.6, $p = 0.001$ with whole days permuted). With one sample per day, the median $R^2$ was 0.091–0.095 and 91% of 200 draws gave $p < 0.05$. In this dataset, distance to shore explained a further 3.5% after day of year ($p = 0.001$). The NMDS ordination showed the same seasonal gradient (Supporting Figure 3). Distance to shore did not differ among seasons (medians: spring 831 m, summer 848 m, autumn 2,163 m; Kruskal-Wallis $\chi^2 = 2.22$, $df = 2$, $p = 0.33$; Supporting Figure 4). Only three ~3 km grid cells were sampled in every season, however; in those cells the effect size was similar ($R^2$ = 0.066–0.114) but not significant ($p$ = 0.20–0.34), so seasonal and spatial effects cannot be fully separated. Dispersion differed among months (betadisper $F = 5.21$, $p = 0.001$ in the main 92-sample dataset; $F = 5.05$, $p = 0.001$ in all 101 samples) and seasons ($F = 6.42$, $p = 0.005$; mean distance to centroid: spring 0.48, summer 0.55, autumn 0.53).

In the main analysis ($n = 92$), eight taxa were seasonal indicators under free permutation (BH $p < 0.05$), six of which remained significant under whole-day permutation (BH $p$ = 0.024–0.037): blue whiting, pollack, anglerfish, and common dab in spring, and fivebeard rockling and European eel in autumn. Sandeels and goldsinny wrasse were weaker under whole-day permutation (BH $p$ = 0.059 and 0.085), and no taxon characterized summer (Supporting Table 11). In all 101 samples, nine of the 14 seasonal indicator taxa remained significant under whole-day permutation (BH $p$ = 0.021–0.039): blue whiting, sandeels, anglerfish, long rough dab, butterfish, garfish, and common dab in spring, and fivebeard rockling and European eel in autumn. Pollack, goldsinny wrasse, sardine, and Atlantic horse mackerel were weaker (BH $p$ = 0.054–0.096), and herring was an indicator only under free permutation (BH $p = 0.146$ under whole-day permutation; workbook sheet 7). Changing the relative read threshold retained the same 101 samples and 100–107 taxa, left the seasonal effect unchanged ($R^2$ = 0.085–0.089, $p = 0.001$), returned 13–16 indicators (13–14 shared with the main result) and kept median taxa per sample at about 16–17 in spring and 7 in summer.

Taxa per sample increased with total fish reads (Spearman $\rho = 0.33$, $p < 0.05$) and decreased with sprat’s share of fish reads ($\rho = -0.41$, $p < 0.05$; Supporting Figure 5). Total fish reads were not lower in summer, but in June, July, and September about half of fish reads were sprat, leaving fewer reads for other taxa (Supporting Table 12). In a binomial GLM of taxon detections, summer remained lower after accounting for log fish reads and sprat share (coefficient = -0.31, $p < 0.05$).

#### S9. Robustness of differences among megafauna encounters

In the main model, the megafauna-group effect ($R^2 = 0.067$, $n = 92$) held under within-day permutation ($p = 0.002$), with single-species encounters only ($R^2 = 0.074$, $p < 0.05$), within PCR “batch A” ($R^2 = 0.092$, $p < 0.05$) and with one sample per day (median $R^2 = 0.112$; 81% of times $p < 0.05$). It depended on grey seal samples: without them, groups did not differ ($R^2 = 0.031$, $p = 0.62$; Supporting Table 13). In pairwise comparisons, grey seal samples differed from minke whale samples ($R^2 = 0.064$, BH $p = 0.012$ under within-day permutation) and, less clearly, from common dolphin samples ($R^2 = 0.060$, BH $p = 0.045$, close to the significance threshold). Seal vs. no megafauna recorded (BH $p = 0.24$) was significant only under free permutation; few days included both groups (four to seven), which limits the power of within-day tests. Minke whale and common dolphin samples did not differ under either permutation analysis (Supporting Table 14). Grey seal samples were the least dispersed (0.48 vs. 0.52–0.56; betadisper $F = 5.45$, $p = 0.002$) and were all collected close to shore (median 600 m; Supporting Figure 6), so habitat and seal presence cannot be separated.

Of the eight grey seal indicator taxa, three remained significant under within-day permutation: ballan wrasse (*Labrus bergylta*, IndVal = 0.64, BH $p = 0.021$), tompot blenny (*Parablennius gattorugine*, 0.64, 0.021) and shanny (*Lipophrys pholis*, 0.64, 0.021). *Symphodus* (BH $p = 0.056$), sandeels (0.091) and Portuguese blenny (*P. ruber*, 0.174) did not. No taxa were associated with minke whale or common dolphin samples under either analysis. Feeding state ($n = 58$ samples on 32 days) had a small effect in the main model ($R^2 = 0.026$, $p = 0.034$); with predator identity added, p was 0.039 under free and 0.072 under within-day permutation, with only seven days including both feeding and non-feeding samples. Dispersion did not differ with feeding ($F = 1.28$, $p = 0.25$).

#### S10. Prey models

In the main analysis ($n = 92$, encounter group as a fixed effect), sprat could not be modeled as presence/absence because it was detected in 88 of 92 samples. Prey GAMs showed no residual misfit, and concurvity between day of year and distance to shore was moderate (worst concurvity 0.25 for day of year and 0.46 for distance, reflecting the nearshore position of grey seal encounters; Supporting Table 15). With a day random effect, no prey group had a significant seasonal trend (BH $p \geq 0.27$). Under whole-day permutation, sandeels remained significant after BH correction (BH $p = 0.024$), while Atlantic horse mackerel, whiting, and Trisopterus spp. were significant before but not after correction ($p = 0.026–0.046$; BH $p = 0.068–0.069$). The *Trisopterus* model separated completely (11 detections concentrated in spring and autumn), so this group is reported descriptively. Prey occurrence did not differ among encounter groups (BH $p \geq 0.31$). In all 101 samples without encounter group, no prey group had a significant seasonal trend after BH correction, either with a day random effect (BH $p > 0.10$) or under whole-day permutation (BH $p > 0.16$). Without the random effect and without permutation, herring, sandeels, and Atlantic horse mackerel would have appeared significant in both datasets, indicating that the apparent trends arise from repeated samples on the same days. Atlantic mackerel (5 detections) was not modeled.

In the main model ($n = 92$), the sprat eDNA index changed with day of year ($p = 0.019$) and differed among encounter groups ($p = 0.040$), but not with distance to shore ($p = 0.68$). The seasonal effect was supported when values at 0 ($n = 4$) and 1 ($n = 3$) were moved $10^{-3}$ from the bounds ($p = 0.024$) and in a binomial GAMM of sprat versus other fish reads ($p = 0.009$), but not when boundary samples were removed ($p = 0.45$) or under whole-day permutation ($p = 0.080$; Supporting Table 16). In all 101 samples without encounter group, the seasonal increase was supported when values at 0 ($n = 6$) and 1 ($n = 3$) were moved $10^{-4}$ or $10^{-3}$ from the bounds ($p = 0.026–0.027$), under a 0–1 transformation ($p = 0.032$) and in the binomial GAMM ($p = 0.004$), and was weaker when boundary samples were removed ($p = 0.26$) and under whole-day permutation ($p = 0.084$). The highest sprat share was 1, so the index equals the raw share of fish reads.

#### S11. Marker comparison and taxonomic resolution

In the 88 paired samples, 16S detected more fish taxa than 12S (median 8 vs. 4; paired Wilcoxon $p < 0.001$). The difference was unchanged at matched sequencing depth (median 8 vs. 4 taxa and a paired difference of 4 in all 200 iterations; 16S detected more taxa in 80 of 88 samples, the same number in 3, and fewer in 5; Supporting Figure 7) and at genus level (7.5 vs. 4 at full depth; 7 vs. 4 at matched depth). Of 86 genus-level units, 19 were detected significantly more often by 16S and none by 12S (Supporting Table 17). Atlantic mackerel (*Scomber*) and Montagu’s blenny (*Coryphoblennius*) were detected more often by 12S without reaching significance (BH $p = 0.056$ and 0.071), and *Gaidropsarus* was never detected by 12S.

Where both markers detected a taxon in the same sample, its share of fish reads was strongly correlated between markers (Spearman $\rho = 0.81$, 340 taxon–sample pairs across 54 taxa and 85 samples; $\rho = 0.68$ for raw read counts and 0.74 with clupeids excluded). For the 16 taxa detected by both markers in at least eight samples, correlations ranged from 0.58 to 0.98 (all $p < 0.05$), and the median within-sample correlation was 0.75 (34 samples sharing at least four taxa; workbook sheet 18). *Ciliata septentrionalis* (15 samples) and *Trisopterus minutus* (11 samples) were detected only by 12S. Both were assigned identically by BLASTn and MitoFish, and their 12S ASVs differed from congeneric 12S ASVs by 6–8 bp (*C. septentrionalis* vs. *C. mustela*; *T. minutus* vs. *T. esmarkii*), so they represent distinct sequences. 16S did not detect either species above the filter but detected the congeners *C. mustela* (21 samples) and *T. luscus* (4 samples). At genus level, the markers did not differ for *Ciliata* (13 vs. 15 single-marker detections, BH $p = 0.92$) or *Trisopterus* (11 vs. 4, BH $p = 0.19$), consistent with incomplete 16S reference coverage for these species. The two 12S reference routes agreed for 154 of 237 fish ASVs; most disagreements were rank differences or non-regional names (e.g. MitoFish assigned the dominant clupeid ASV to Pacific herring, *Clupea pallasii*). In 25 16S samples (none for 12S), a genus or family was detected alongside one of its own species (e.g. Pleuronectidae with common dab, *Gobius* with *G. niger*). Removing the higher-rank taxon in those samples left median 16S taxa per sample at 8 and changed seasonal medians by at most one taxon.

#### S12. Sample sizes and marine mammal detections

Sample sizes for each analysis are given in Supporting Table 18. Minke whales were recorded in 33 samples on 20 days: 18 with minke whale alone and 15 with common dolphin. Common dolphins were recorded in 42 samples and grey seals in 19. Fifteen samples had no megafauna species entered in the field record; these were taken on megafauna encounter days and are not megafauna-free controls. Of 55 marine mammal detections with ≥10 reads, the relative threshold (≥0.1% of vertebrate reads) removed five low-read calls, three of them in a sample dominated by common dolphin reads (B109W: orca 24, striped dolphin 19, and unassigned Delphinidae 18 reads, alongside 12,755 common dolphin reads); this did not change the comparison with sightings except for one fewer common dolphin detection without a sighting (workbook sheet 17). Nine samples with other species (basking shark 4, bottlenose dolphin 3, harbour porpoise 1, Risso’s dolphin 1) were excluded from group comparisons.

#### Supporting information references

### Supporting Figures

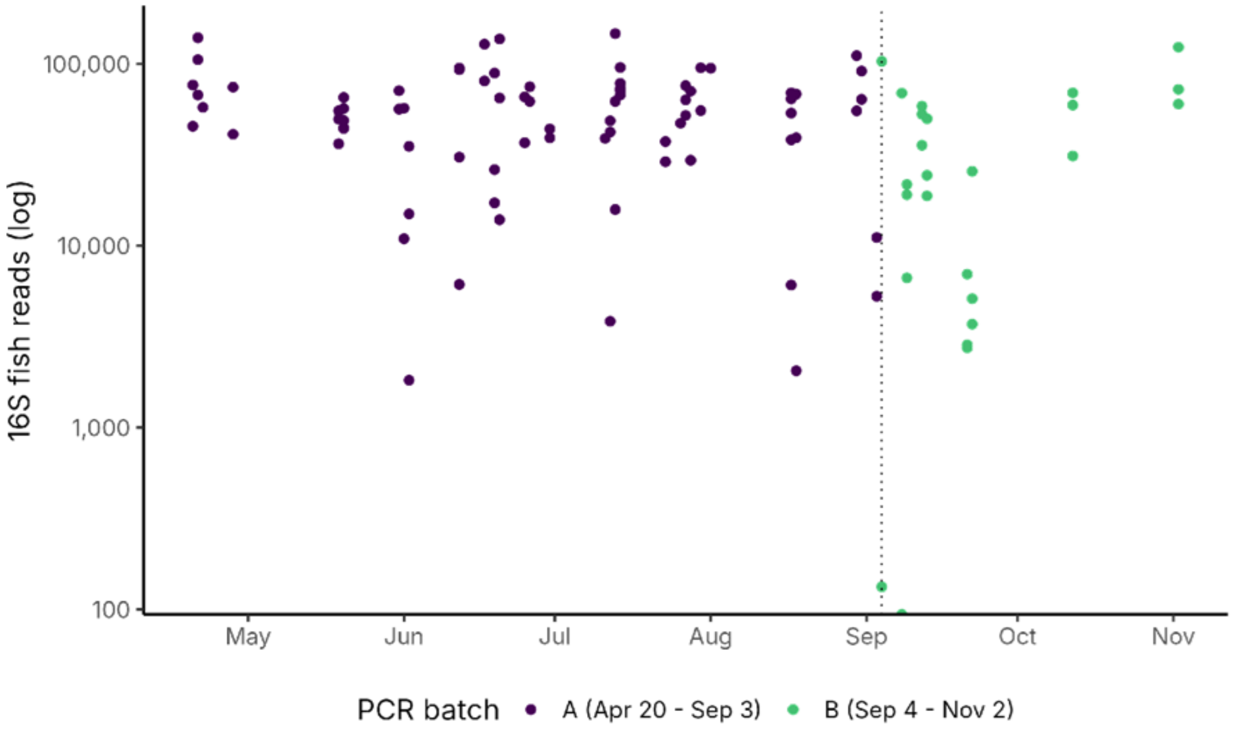



Supporting Figure 1. 16S fish reads per sample (log scale) by collection date, colored by PCR batch. The dotted line marks the change from “batch A” to “batch B” (according to AllGenetics reporting).

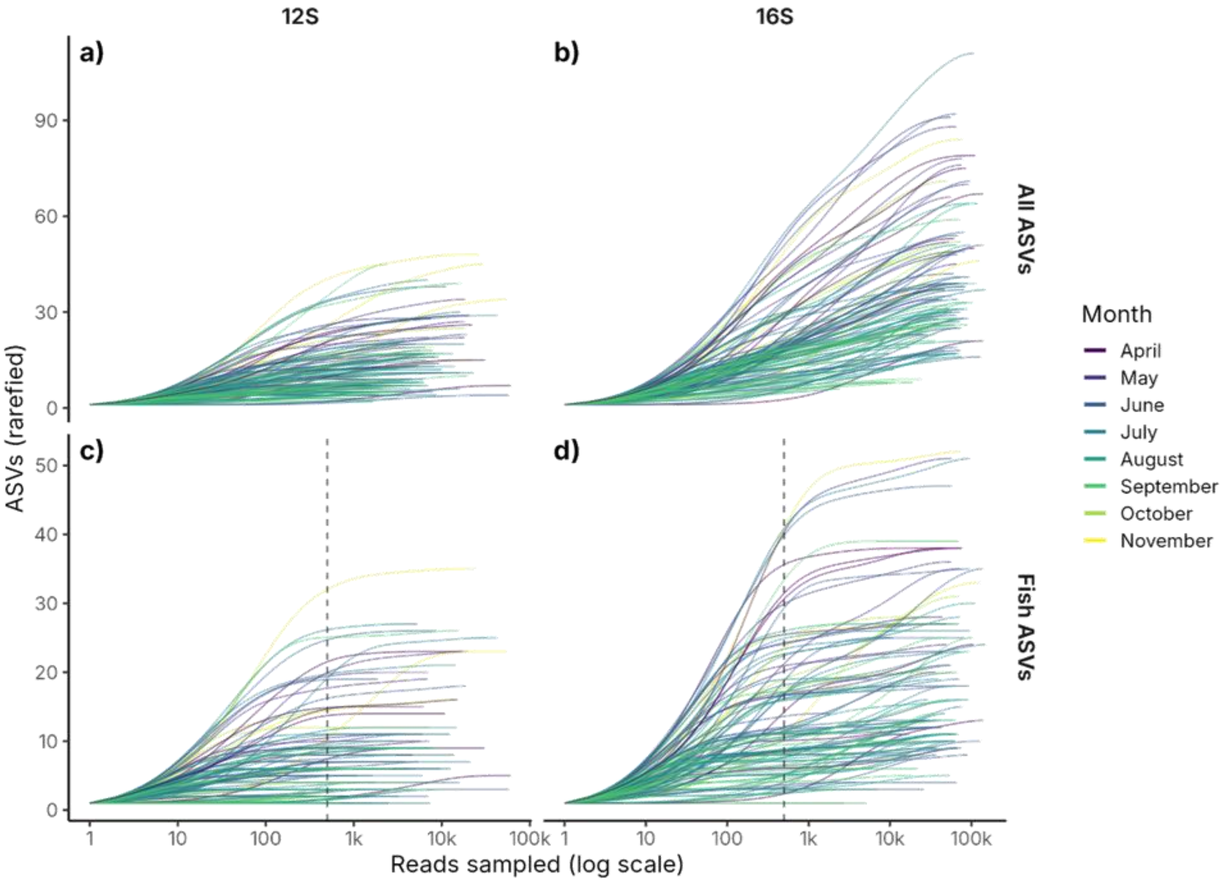


Supporting Figure 2. Rarefaction curves of ASVs per sample against reads sampled (log scale), from the provider's unfiltered read tables: a) 12S and b) 16S, all ASVs; c) 12S and d) 16S, fish ASVs only. Lines are samples, colored by month; the dashed line on the fish panels marks the 500 fish-read retention threshold.

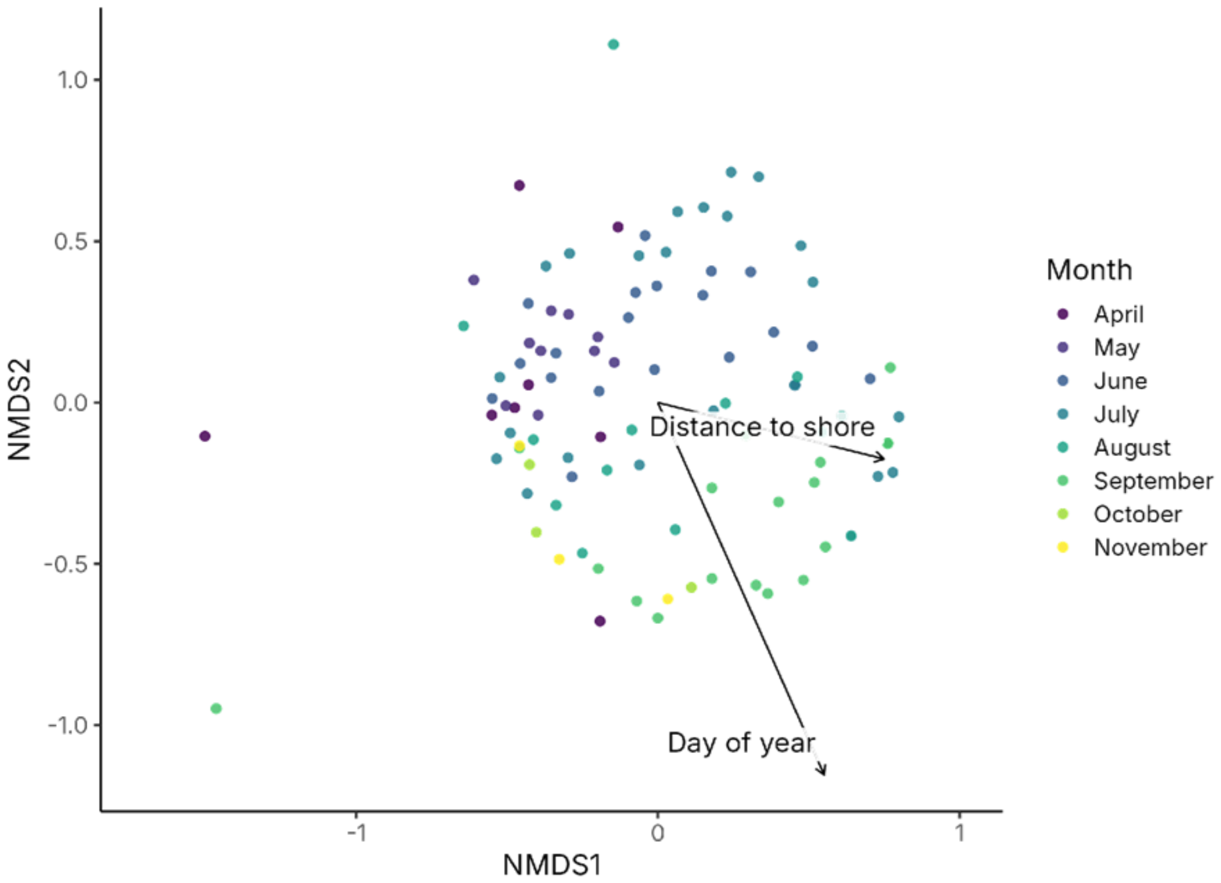


Supporting Figure 3. Non-metric multidimensional scaling of 16S fish communities (Jaccard dissimilarity on presence/absence of the taxa in >10% of samples, $n = 101$, stress = 0.25), colored by month. Arrows show vectors for day of year ($R^2 = 0.32$, $p = 0.001$) and log10 distance to shore ($R^2 = 0.12$, $p = 0.004$).

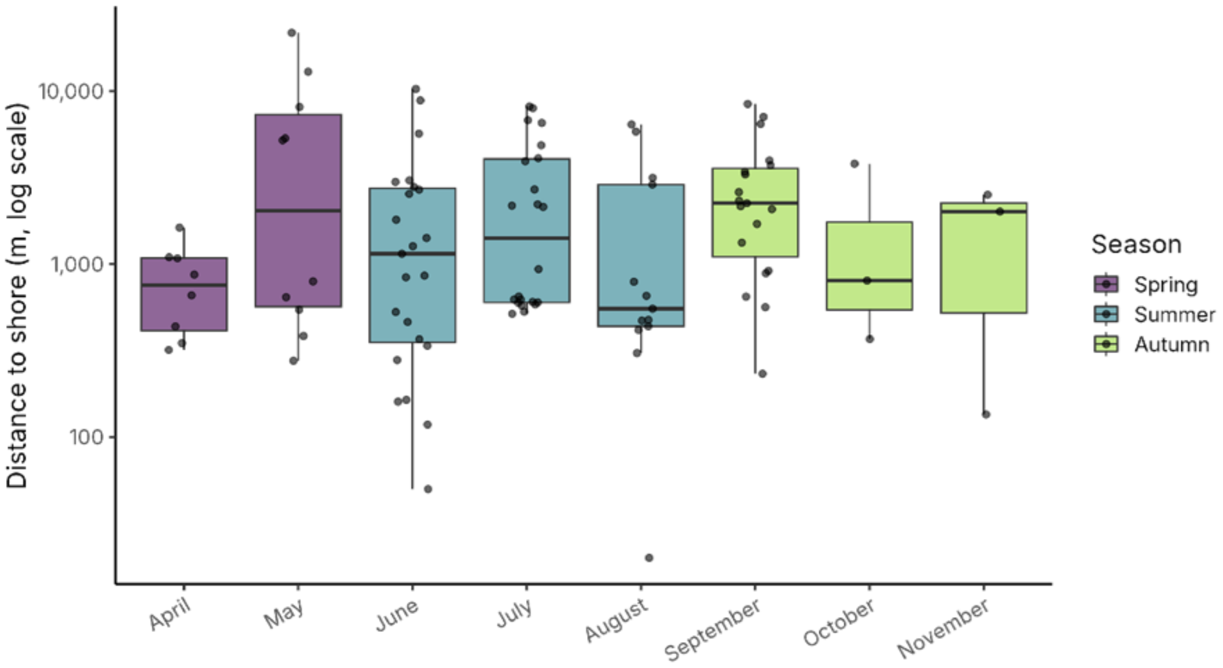


Supporting Figure 4. Distance to shore (log scale) of 16S retained samples by month. Points are samples, boxes show medians and interquartile ranges.

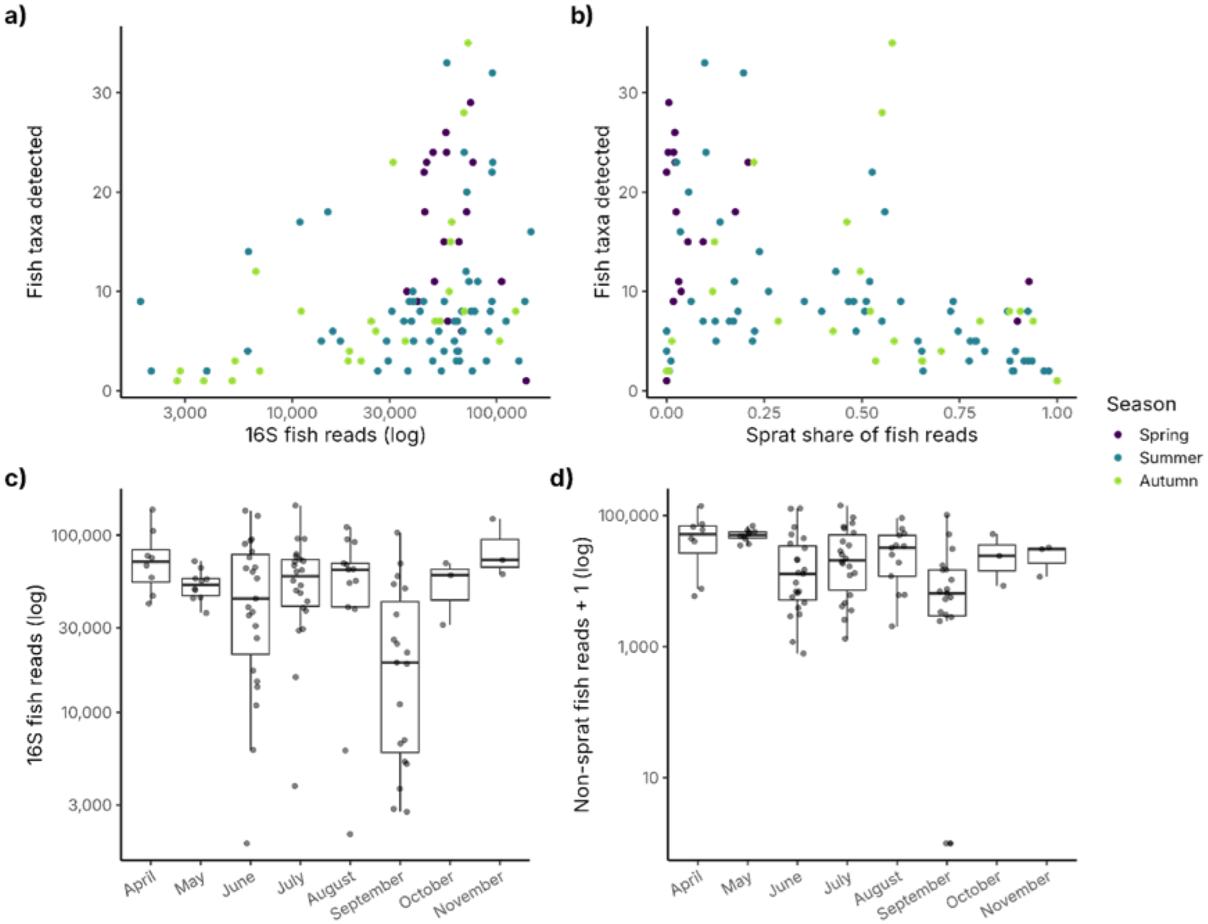


Supporting Figure 5. Fish taxa per sample in relation to sequencing depth and sprat dominance (16S). a) Taxa per sample vs. total fish reads (log scale), b) taxa per sample vs. sprat’s share of fish reads; points are colored by season. c) Total fish reads and d) non-sprat fish reads (+1, log scale) per sample by month; boxes show medians and interquartile ranges.

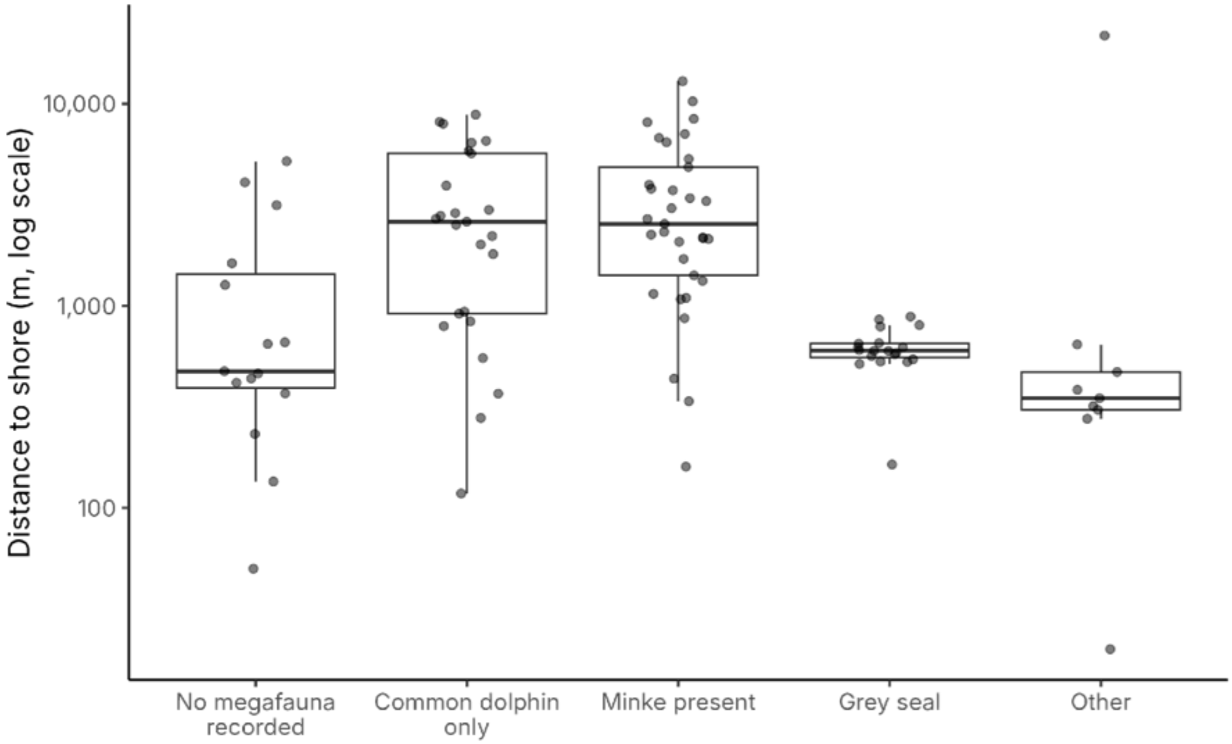


Supporting Figure 6. Distance to shore (log scale) by marine megafauna group, 16S retained samples (n = 101). “Other” (n = 9: basking shark, bottlenose dolphin, harbour porpoise, and Risso’s dolphin) was excluded from group comparisons.

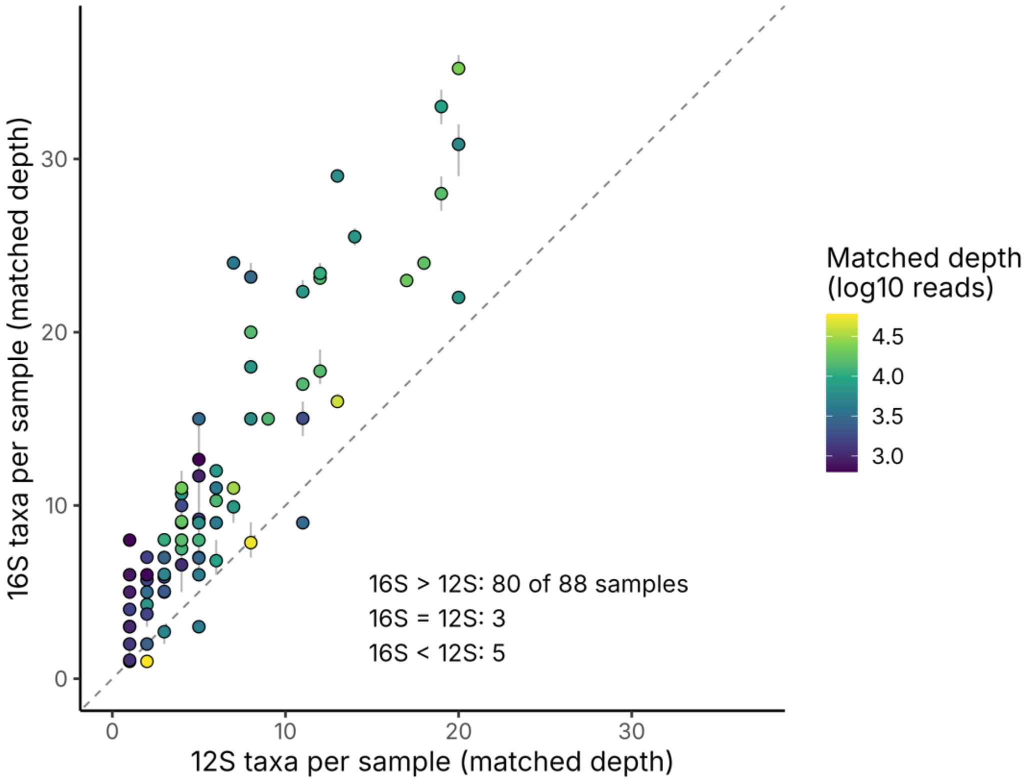


Supporting Figure 7. Fish taxa per sample detected by 12S and 16S at matched sequencing depth in the 88 paired samples. The 16S fish reads of each sample were subsampled without replacement to its 12S fish-read count, detection thresholds were reapplied, and subsampling was repeated 200 times. Points show the mean number of taxa across iterations (fill: matched depth, log10 reads), grey bars the 2.5–97.5% range, and the dashed line equal richness. 16S detected more taxa in 80 samples, the same number in 3, and fewer in 5.

### Supporting Tables

Supporting Table 1. Metabarcoding primers and PCR conditions.

| | **12S MiFish-U** | **16S Fish16S** |
|---|---|---|
| Reference | Miya et al. (2015) | Shaw et al. (2016) |
| Forward primer (5′-3′) | MiFish-U-F: GTCGGTAAAACTCGTGCCAGC | Fish16SF: CGAGAAGACCCTWTGGAGCTTIAG |
| Reverse primer (5′-3′) | MiFish-U-R: CATAGTGGGGTATCTAATCCCAGTTTG | Fish16SR: GGTCGCCCCAACCRAAG |
| 5′ tails | Illumina sequencing-primer sequences | Illumina sequencing-primer sequences |
| Amplicon length including primers (bp) | ~220 | ~40–150 |
| Insert after primer removal (bp) | ~172 | ~68 |
| DNA extract | 1.25 µL | 2.5 µL |
| Master mix | 3.13 µL | 6.25 µL + CES 1X |
| Annealing | 55 °C, 45 s | 55 °C, 60 s |
| PCR controls | BPCRP1, BPCRP2 | BPCRP3, BPCRP4 |

Supporting Table 2. Reads in PCR negative controls.

| Control | Marker | Total reads | Fish reads | Fish ASVs |
|---|---|---|---|---|
| BPCRP1 | 12S | 0 | 0 | 0 |
| BPCRP2 | 12S | 213 | 3 | 1 |
| BPCRP3 | 16S | 9 | 0 | 0 |
| BPCRP4 | 16S | 11 | 11 | 1 |

Supporting Table 3. Reads, fish ASVs, and sample retention by marker (one row per sample and marker).

| | 12S | 16S |
| --- | --- | --- |
| Samples sequenced | 103 | 103 |
| Samples retained (≥500 fish reads) | 90 | 101 |
| Median reads per sample, all ASVs | 5,863 | 66,073 |
| Median fish reads, retained samples (range) | 4,444 (631–60,391) | 53,684 (1,821–146,929) |
| Median fish ASVs per retained sample (range) | 6 (1–34) | 11 (1–47) |
| Median fish taxa per retained sample | 4 | 8 |
| Retained samples with 500–999 fish reads | 11 | 0 |
| Samples not retained | B35W, B49W, B62W, B65W, B78W, B80W, B88W, B91W, B92W, B95W, B102W, B104W, B105W | B87W, B89W |

Supporting Table 4. Taxonomic assignments changed during manual review. Reads are totals across all samples and before filtering.

| Marker | Original assignment | Accepted taxon | ASVs | Reads | Reason |
| --- | --- | --- | --- | --- | --- |
| 12S | *Clupea, C. harengus, C. pallasii, Sprattus sprattus* | Clupea/Sprattus | 42 | 247,367 | 12S does not separate herring and sprat |
| 12S | *Ammodytes japonicus, A. marinus, A. tobianus, Gymnammodytes semisquamatus, Hyperoplus immaculatus, Ammodytidae* | Ammodytidae | 24 | 50,832 | Sandeel species not reliably separated |

| Marker | Original assignment | Accepted taxon | ASVs | Reads | Reason |
| --- | --- | --- | --- | --- | --- |
| 16S | *Ammodytes, A. personatus, G. semisquamatus, Ammodytidae* | Ammodytidae | 29 | 384,279 | Sandeel species not reliably separated |
| 12S | *Symphodus melops, S. melanocercus* | Symphodus | 5 | 9,863 | Mediterranean name; congeners merged |
| 16S | *Symphodus melops* | Symphodus | 2 | 72,494 | Merged to genus to match 12S |
| 12S, 16S | *Hippoglossoides elassodon* | Hippoglossoides | 2, 1 | 1,015, 25,349 | Pacific name; regional congener is H. platessoides |
| 12S | *Platichthys stellatus* | Platichthys | 1 | 2,717 | Pacific name; regional congener is P. flesus |
| 16S | *Kareius bicoloratus × Platichthys stellatus* | Platichthys | 1 | 11,526 | Pacific hybrid name; probably P. flesus |
| 16S | *Pseudopleuronectes herzensteini* | Pleuronectidae | 1 | 337 | Pacific name |
| 16S | *Anguilla rostrata* | Anguilla anguilla | 1 | 1,051 | European eel is the regional species |
| 16S | *Alosa sapidissima* | Alosa | 1 | 335 | NW Atlantic name |
| 16S | *Pungitius sinensis* | Pungitius | 1 | 0 | East Asian |
| 12S, 16S | *Atherina boyeri, A. presbyter* | Atherina | 2, 1 | 1,376, 4,151 | Congeners not separated |
| 16S | *Micromesistius, Micromesistius environmental sample* | Micromesistius poutassou | 7 | 148,944 | Only Micromesistius species in the region |
| 16S | *Zeus, Zeus environmental sample* | Zeus faber | 3 | 1,670 | Only Zeus species in the region |
| 12S | *Oncorhynchus mykiss* | removed | 2 | 572 | Aquaculture / food contamination |

| Marker | Original assignment | Accepted taxon | ASVs | Reads | Reason |
| --- | --- | --- | --- | --- | --- |
| 16S | *Oncorhynchus mykiss* | removed | 1 | 5,466 | Aquaculture / food contamination |
| 12S | *Oreochromis niloticus* | removed | 1 | 79 | Food / laboratory contamination |
| 12S | *Lutjanus* | removed | 1 | 35 | Indo-Pacific |
| 16S | *Thunnus tonggol* | removed | 1 | 7,982 | Indo-Pacific tuna |
| 16S | *Coregonus baunti* | removed | 1 | 7,649 | Siberian freshwater species |

Supporting Table 5. Metadata descriptions of the ASV-level taxonomy table (all 629 fish ASVs: 237 for 12S, 392 for 16S; full table in workbook sheet 2).

| Column | Content |
| --- | --- |
| marker, ASV | Marker and ASV identifier |
| assignment_BLAST | BLASTn (core_nt, September 2025) lowest-common-ancestor assignment, used in all analyses |
| assignment_MitoFish_Mitohelper | 12S only: MitoFish assignment via Mitohelper |
| accepted_taxon | Taxon after manual review; “removed” for excluded ASVs |
| action | Review decision and reason |
| family, class | Family and class of the accepted taxon |
| comparison_unit | Unit for the genus-level marker comparison |
| potential_prey_group | Sprat, Atlantic herring, sardine, sandeels, Atlantic horse mackerel, whiting, Trisopterus spp., or Atlantic mackerel (not modeled) |
| total_reads | Reads across all 103 samples before filtering |
| reads_in_PCR_controls | Reads in the marker’s pooled PCR controls |
| samples_detected_after_filter | Retained samples in which the ASV passed the per-sample filter |

Supporting Table 6. Pairwise differences (bp) between clupeid ASVs and reference mitogenomes (ASV-level detail in workbook sheets 3 and 4).

| | 16S Fish16S (~68 bp) | 12S MiFish-U (~172 bp) |
|---|---|---|
| Herring vs. sprat references | 8–10 positions | 2 positions (alignment sites 34 and 82) |
| Variation among references of one species | 0–1 | 0 at the two diagnostic sites |
| ASVs assigned to herring | 31 ASVs, 240,388 reads; 0–3 bp from herring, 8–11 bp from sprat | 4 ASVs, 7,576 reads; herring pattern at both diagnostic sites |
| ASVs assigned to sprat | 77 ASVs, 2,315,610 reads; 0–2 bp from sprat, 6–10 bp from herring | none |
| Ambiguous ASVs | none | 36 ASVs, 248,493 reads, including the dominant ASV (222,616 reads, 81 samples), 2 bp from both references |

Supporting Table 7. 2023 Baltimore pilot samples, 12S MiFish-U.

| Sample | Date | Megafauna recorded | Feeding | Vertebrate reads | Bacterial reads | Bacterial proportion | Fish taxa | Marine mammal reads |
|---|---|---|---|---|---|---|---|---|
| B2W | 14 Aug 2023 | none | No | 15,547 | 90,280 | 85% | 1 (Cepola macrophthalma) | humpback whale 783 |
| B3W | 15 Aug 2023 | harbour porpoise | No | 1,866 | 95,907 | 98% | 0 | none |
| B5W | 24 Aug 2023 | bottlenose dolphin | Yes | 32,471 | 107,285 | 77% | 2 (sprat 7,853; sea bass 5) | none |
| B6W | 25 Aug 2023 | “Nbw” | No | 45,861 | 26,941 | 37% | 8 | bottlenose dolphin 8,094; Odontoceti 305 |
| B7W | 1 Oct 2023 | fin whale | Yes | 26,872 | 57,709 | 68% | 0 | fin whale 13,716 |
| B8W | 24 Oct 2023 | common dolphin, minke whale | Yes | 115,968 | 24,915 | 18% | 1 (sprat 96,949) | common dolphin 680 |

Supporting Table 8. Samples retained (≥500 fish reads) by month and marker.

| Month | Collected | Sampling days | 12S | 16S | Both |
| --- | --- | --- | --- | --- | --- |
| April | 8 | 4 | 8 | 8 | 8 |
| May | 10 | 3 | 10 | 10 | 10 |
| June | 23 | 9 | 21 | 23 | 21 |
| July | 22 | 9 | 20 | 22 | 20 |
| August | 13 | 5 | 11 | 13 | 11 |
| September | 21 | 8 | 14 | 19 | 12 |
| October | 3 | 1 | 3 | 3 | 3 |
| November | 3 | 1 | 3 | 3 | 3 |
| Total | 103 | 40 | 90 | 101 | 88 |

Supporting Table 9. Fish taxa detected after filtering, by marker and taxonomic rank (detection frequency of each taxon in workbook sheet 13).

| | 12S | 16S |
| --- | --- | --- |
| Fish taxa | 76 | 103 |
| Species | 69 | 82 |
| Species pair (Clupea/Sprattus) | 1 | 0 |
| Genus | 4 | 13 |
| Family | 2 | 6 |
| Order (or above) | 0 | 2 |
| Taxa in >10% of samples | 20 | 32 |
| Taxa in >5% of samples | 30 | 44 |
| Taxa in one sample only | 18 | 22 |

Supporting Table 10. Seasonal PERMANOVA under alternative subsets and permutations: joint effect of day of year and day of year$^2$, fitted after log10 distance to shore (and encounter group in the main model) (16S presence/absence, Jaccard).

| Model or subset | n (days) | $R^2$ | p, free | p, whole-day |
|---|---|---|---|---|
| Main model: encounter group as a covariate | 92 (40) | 0.093 | 0.001 | 0.001 |
| Distance to shore in the main model (after day of year and encounter group) | 92 (40) | 0.009 | 0.54 | 0.22 (within-day) |
| All 101 samples, without encounter group | 101 (40) | 0.089 | 0.001 | 0.001 |
| Same 92 samples, without encounter group | 92 (40) | 0.086 | - | 0.001 |
| Day of year fitted before distance | 101 (40) | 0.094 | 0.001 | 0.001 |
| Grey seal encounters removed | 82 (37) | 0.114 | 0.001 | 0.001 |
| October–November removed | 95 (38) | 0.088 | 0.001 | 0.001 |
| PCR "batch A" only | 78 | 0.076 | - | 0.004 |
| Taxa in >5% of samples | 101 (40) | 0.085 | - | 0.001 |
| Sprat removed | 98 | 0.079 | - | 0.001 |
| Same ~3 km grid cells in all seasons | 38 (3 cells) | 0.066 | - | 0.34 |
| Same ~1.5 km grid cells in all seasons | 23 (2 cells) | 0.114 | - | 0.20 |
| One random sample per day (200x) | 40 (40) | median 0.091–0.095 | - | median 0.005; 91% of times < 0.05 |

Supporting Table 11. Seasonal indicator taxa (IndVal.g; 16S) in the main analysis (n = 92) under free and whole-day permutation, Benjamini–Hochberg adjusted; taxa with BH $p < 0.1$ under free permutation are shown. Bold: significant under whole-day permutation. Results for all 101 samples are given in workbook sheet 7.

| **Taxon** | **Season** | **IndVal** | **BH p, free** | **BH p, whole-day** |
|---|---|---|---|---|
| Blue whiting (*Micromesistius poutassou*) | Spring | 0.68 | 0.011 | **0.024** |
| Pollack (*Pollachius pollachius*) | Spring | 0.68 | 0.011 | **0.024** |
| Anglerfish (*Lophius piscatorius*) | Spring | 0.54 | 0.041 | **0.037** |

| Taxon | Season | IndVal | BH p, free | BH p, whole-day |
| --- | --- | --- | --- | --- |
| Common dab (*Limanda limanda*) | Spring | 0.49 | 0.048 | **0.024** |
| Fivebeard rockling (*Ciliata mustela*) | Autumn | 0.70 | 0.011 | **0.024** |
| European eel (*Anguilla anguilla*) | Autumn | 0.58 | 0.024 | **0.032** |
| Sandeels (Ammodytidae) | Spring | 0.62 | 0.032 | 0.059 |
| Goldsinny wrasse (*Ctenolabrus rupestris*) | Spring | 0.59 | 0.032 | 0.085 |
| Atlantic horse mackerel (*Trachurus trachurus*) | Autumn | 0.51 | 0.057 | 0.157 |

Supporting Table 12. Monthly medians of taxa per sample, fish reads, and sprat share, 16S retained samples.

| Month | Samples | Taxa per sample | Fish reads | Non-sprat fish reads | Sprat proportion |
| --- | --- | --- | --- | --- | --- |
| April | 8 | 10 | 70,978 | 52,488 | 0.02 |
| May | 10 | 18 | 52,451 | 50,175 | 0.03 |
| June | 23 | 8 | 43,892 | 12,891 | 0.51 |
| July | 22 | 8 | 58,788 | 20,846 | 0.50 |
| August | 13 | 6 | 63,838 | 32,127 | 0.17 |
| September | 19 | 5 | 19,096 | 6,516 | 0.55 |
| October | 3 | 15 | 59,397 | 24,200 | 0.22 |
| November | 3 | 17 | 72,441 | 30,593 | 0.58 |

Supporting Table 13. Encounter-group PERMANOVA, fitted after day of year, day of year$^2$, and log10 distance to shore.

| Model or subset | n (days) | $R^2$ | p, free | p, within-day |
| --- | --- | --- | --- | --- |
| Four groups (minke present, common dolphin only, grey seal, no megafauna recorded) | 92 (40) | 0.067 | 0.001 | 0.002 |
| Single-species encounters only | 75 (38) | 0.074 | 0.001 | 0.010 |
| PCR “batch A” only | 69 (31) | 0.092 | - | 0.001 |
| Grey seals removed (three groups) | 73 (37) | 0.031 | - | 0.62 |
| One random sample per day (200x) | 40 (40) | median 0.112 | - | median 0.01; 81% of times<br>< 0.05 |

Supporting Table 14. Pairwise comparisons among encounter groups, with day of year, day of year$^2$, and log10 distance to shore as covariates (n = 92), Benjamini–Hochberg adjusted. “Days with both” = the number of sampling days where both groups were sampled (which limits the power of within-day tests).

| Comparison | $R^2$ | BH p, free | BH p, within-day | Days with both |
| --- | --- | --- | --- | --- |
| Grey seal vs. no megafauna recorded | 0.088 | 0.002 | 0.24 | 4 |
| Grey seal vs. minke present | 0.064 | 0.002 | 0.012 | 7 |
| Grey seal vs. common dolphin only | 0.060 | 0.002 | 0.045 | 7 |
| Common dolphin only vs. no megafauna recorded | 0.036 | 0.095 | 0.88 | 2 |
| Minke present vs. no megafauna recorded | 0.027 | 0.16 | 0.11 | 5 |
| Minke present vs. common dolphin only | 0.014 | 0.53 | 0.88 | 6 |

Supporting Table 15. Binomial GAMs of prey detection in the main analysis (16S; *Trisopterus* spp. from either marker; n = 92; s(doy, k = 5) + s(log_dist, k = 4) + encounter group + s(day, bs = "re")): day-of-year p-values with a day random effect and under whole-day permutation, and model diagnostics. Sprat (88 of 92 samples) was not modeled; results for all 101 samples without encounter group are given in workbook sheet 12.

| Prey | n detections | p doy (BH), day random effect | p doy (BH), whole-day permutation | k-index doy (p) | Residual check (p) |
|---|---|---|---|---|---|
| Atlantic herring | 39 | 0.13 (0.27) | 0.17 (0.20) | 1.00 (0.46) | 0.67 |
| Sardine | 35 | 0.97 (1.00) | 1.00 (1.00) | 1.11 (0.81) | 0.96 |
| Sandeels | 43 | 0.14 (0.27) | 0.004 (0.024) | 1.35 (1.00) | 0.65 |
| Atlantic horse mackerel | 18 | 0.18 (0.27) | 0.046 (0.069) | 1.19 (0.98) | 0.40 |
| Whiting | 11 | 0.087 (0.27) | 0.034 (0.068) | 1.04 (0.78) | 0.96 |
| *Trisopterus* spp. | 11 | − | 0.026 (0.068) | 1.48 (1.00) | 0.05 |

Supporting Table 16. Sprat eDNA index: day-of-year and distance effects under alternative treatments of boundary values, main analysis (n = 92, encounter group included; 4 samples at 0, 3 at 1) and all 101 samples without encounter group.

| Treatment | n | p doy | p distance |
|---|---|---|---|
| Beta GAM, values moved to $10^{-4}$ and $1 - 10^{-4}$ (main) | 92 | 0.019 | 0.68 |
| Beta GAM, values moved to $10^{-3}$ and $1 - 10^{-3}$ | 92 | 0.024 | 0.60 |
| Beta GAM, boundary samples removed | 85 | 0.45 | 0.28 |
| Binomial GAMM, sprat vs. other fish reads | 92 | 0.009 | 0.85 |
| Beta GAM without day random effect, whole-day permutation | 92 | 0.080 | - |
| All 101 samples without encounter group, values moved to $10^{-4}$ | 101 | 0.026 | 0.040 |
| All 101 samples, binomial GAMM | 101 | 0.004 | 0.091 |
| All 101 samples, whole-day permutation | 101 | 0.084 | - |

Supporting Table 17. Genus-level detections by marker in the 88 paired samples (exact McNemar test, Benjamini–Hochberg adjusted). All units with BH $p < 0.1$ are shown, plus *Ciliata* and *Trisopterus*.

| Unit | Both | 12S only | 16S only | BH p |
|---|---|---|---|---|
| *Clupea/Sprattus* | 68 | 1 | 17 | 0.002 |
| *Ammodytidae* | 27 | 2 | 17 | 0.006 |
| *Sardina* | 20 | 4 | 20 | 0.008 |
| *Pollachius* | 16 | 3 | 23 | 0.002 |
| *Micromesistius* | 10 | 1 | 19 | 0.001 |
| *Gaidropsarus* | 0 | 0 | 22 | <0.001 |
| *Ctenolabrus* | 11 | 4 | 19 | 0.011 |
| *Symphodus* | 8 | 2 | 15 | 0.011 |
| *Conger* | 8 | 3 | 20 | 0.005 |
| *Gobius* | 2 | 3 | 19 | 0.006 |
| *Parablennius* | 8 | 2 | 14 | 0.016 |
| *Anguilla* | 4 | 2 | 13 | 0.024 |
| *Callionymus* | 10 | 4 | 16 | 0.034 |
| *Lipophrys* | 12 | 1 | 8 | 0.085 |
| *Scomber* | 3 | 11 | 2 | 0.056 |
| *Coryphoblennius* | 1 | 6 | 0 | 0.071 |
| *Ciliata* | 6 | 13 | 15 | 0.92 |
| *Trisopterus* | 0 | 11 | 4 | 0.19 |

Supporting Table 18. Samples and sampling days for each analysis.

| Analysis | Marker | Samples | Days |
|---|---|---|---|
| Collected | - | 103 | 40 |
| Retained (≥500 fish reads) | 12S | 90 | 40 |
| Retained (≥500 fish reads) | 16S | 101 | 40 |
| Paired marker comparison | both | 88 | 39 |
| Main community analyses (season and encounter group), indicators, prey GAMs, sprat index | 16S | 92 | 40 |
| All-sample seasonal model (sensitivity) | 16S | 101 | 40 |
| Single-species encounters | 16S | 75 | 38 |
| Feeding (minke whale and common dolphin) | 16S | 58 | 32 |
| Marine mammal eDNA vs. sightings | 12S | 103 | 40 |

Supporting Table 19. Minke whale 12S reads by sample (detection: ≥10 reads and ≥0.1% of the sample's vertebrate reads).

| Sample | Minke whale recorded | Minke whale reads | Detected |
|---|---|---|---|
| B9W | Yes | 12 (0.11%) | Yes |
| B32W | Yes | 93 (5.7%) | Yes |
| B57W | No | 33 (0.26%) | Yes |
| B97W | No | 4 | No |
| B21W, B22W, B94W (fluke-prints) | Yes | 0 | No |
